# Replisome-dependent co-regulation of genes and transposable elements in animals

**DOI:** 10.64898/2026.11.25.769237

**Authors:** Juan C. Rueda-Silva, Miguel V. Almeida, Lisa Lampersberger, Giulia Furlan, Helena Santos-Rosa, Chenming Zeng, Enric Cata Socias, Eric A. Miska

## Abstract

Replisome components are crucial for recycling parental histones and the maintenance of histone modifications through the cell cycle. How multicellular organisms respond to replisome perturbation at the phenotypic and molecular levels remains to be answered. We show that *Caenorhabditis elegans* replisome-histone binding mutants display defects in morphology, inheritance of RNA interference and transgenerational fertility. Analysis of these strains uncovered widespread transcriptional deregulation of fast-evolving gene families, along with imbalances in small RNA levels. Gene deregulation is closely linked to the deregulation of the transposable elements (TEs) contained within them. These TEs contain AT-rich sequence motifs associated with transcription licensing, which may underlie the transcriptional deregulation upon replisome perturbation. Data from mammalian systems reveal a similar response to replisome defects, highlighting an evolutionarily conserved co-regulation of gene families and TEs.

## Introduction

Histone posttranslational modifications (PTMs) are key players in epigenetic regulation, yet the mechanisms behind their inheritance remain largely elusive. During DNA replication, the chromatin organization is disassembled, to be restored in each daughter cell, by a combination of both newly synthetized and recycled parental histones in equal proportions^1–3^. Several components of the replisome machinery facilitate the recycling of the parental histones (Figure 1A). In yeast and mammalian models, the DNA helicase subunit MCM2 (Minichromosome maintenance complex 2) contains a histone-binding domain (HBD) near its N-terminus, which is crucial for the symmetric distribution of parental histones between leading and lagging strands^1–10^. The mutation of this domain results in a bias in the recycling of the parental histones towards the leading strand, defects in the maintenance of repressive chromatin modifications such as the trimethylation of the lysines 9 and 27 of histone H3 (H3K9me3 and H3K27me3 respectively) and chromosomal disjunction defects^1,6,9–11^.

**Figure 1.**
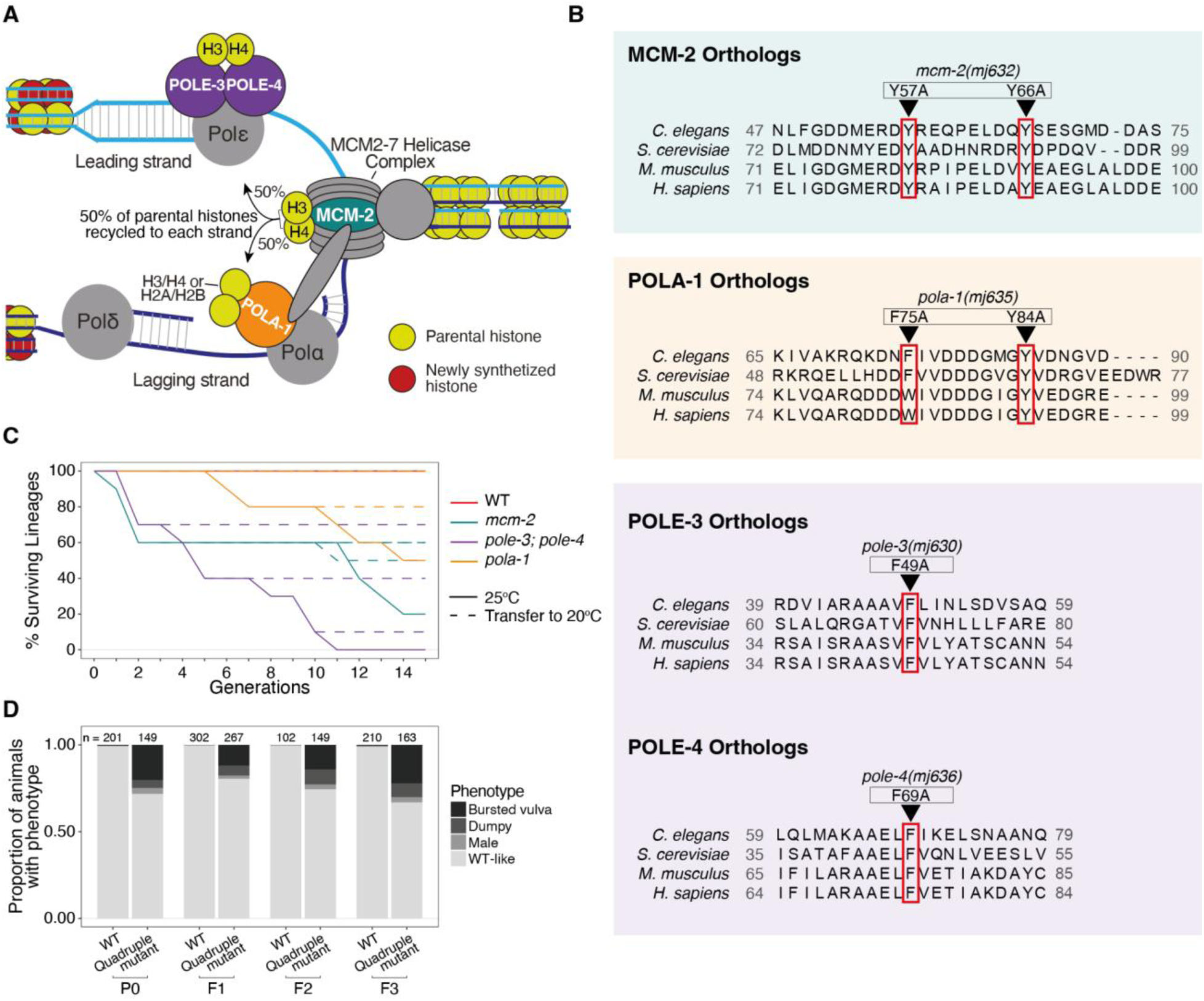
Replisome-mediated histone recycling impacts *C. elegans* morphology and fertility. **(A)** Graphical representation of the replisome components implicated in parental histone recycling evaluated in this study. **(B)** Alignment of the *C. elegans, Saccharomyces cerevisiae, Mus musculus* and *Homo sapiens* orthologs of replisome factors, highlighting the amino acids mutated and names of alleles created in this study. **(C)** The replisome mutants exhibit a Mrt phenotype. In the single mutants this phenotype is rescued by transferring the surviving lineages from 25℃ to 20℃ (dashed lines). *n*=10 lineages per strain. **(D)** Quantification of phenotypes observed in the *mcm-2(mj632); pola-1(mj635); pole-3(mj630); pole-4(mj636)* quadruple mutant worms grown at 20℃. The proportion of the worms exhibiting a mutant phenotype increased in successive generations. *n=*number of animals evaluated at each generation per strain.

In mouse and yeast, the catalytic subunit POLA1 of the DNA polymerase Polα primase-complex contains a HBD near its N-terminus, which can bind either H3-H4 or H2A-H2B dimers, an interaction crucial for the recycling of the parental histones into the lagging strand^10,12–16^. In mice, this recycling plays a role in the maintenance of chromatin modifications such as H3K9me3, H3K27me3 and the ubiquitination of lysines 119 and 120 of histones H2A and H2B respectively (H2AK119ub1 and H2BK120ub1)^12,15^. Similarly, in yeast, the accessory subunit POLD3 of the lagging strand DNA polymerase Polδ binds H3-H4 dimers and that interaction is required for the recycling of parental histones into the lagging strand^17,18^.

In both mice and yeast, POLE3 and POLE4 are two accessory subunits of the leading strand polymerase holoenzyme Polε that dimerize together conferring them a H2A-H2B-like dimer structure^19–22^. This structure facilitates their binding to the catalytic subunit POLE1 and their binding to H3-H4 dimer^19–22^ and recycling of parental histones into the leading strand^11,20–29^. In these systems, this interaction ensures the proper maintenance of H3K9me3 and H3K27me3^21,25,26,28,30^. Additionally, depleting these accessory subunits leads to genome and chromosomal instability in eukaryotes^11,22–24,27,28^.

The impact of replisome-histone interactions on transgenerational epigenetic inheritance (TEI) remains elusive, especially in the context of a multicellular organism that reproduces and grows through cycles of mitosis and meiosis. The nematode *Caenorhabditis elegans* has been widely used for the study of TEI *in vivo*. In *C. elegans,* small RNA pathways (sRNA) can drive transgenerational stable silencing^31–33^. Exogenous double-stranded RNA (exo-dsRNA)-induced gene silencing can persist for approximately 5 generations in absence of its trigger^34–41^. This is due, in part, to the cytoplasmic production of 22G-RNAs, which amplify the silencing signal^39,42–44^. Additionally, multigenerational persistent footprints of certain chromatin modifications, such as the methylation of the lysine 9 of histone H3 (H3K9me), H3K27me3 and trimethylation of lysine 23 of histone H3 (H3K23me3), play an important role in TEI^34,35,45–53^. If replisome-mediated histone recycling plays a role in the maintenance of these footprints remains unclear.

Throughout eukaryotes, including *C. elegans,* the minichromosome maintenance complex 2-7 (MCM-2-7) is also implicated in the licensing of replication initiation^54,55^. Additionally, POLA1 has been shown to be implicated in cell reprogramming across organisms, including in *C. elegans*^56^. The accessory Polε subunits, POLE-3 and POLE-4, are associated with replication origin activation, although in *C. elegans*, the knockout of POLE-4 does not appear to lead to genomic instability by itself^24^.

In this study, we created in *C. elegans* the mutations of the replisome components that have been shown in other organisms to disrupt replication-mediated parental histone recycling. With these strains, we show that the disruption of this process leads to phenotypic defects, deficient sRNA inheritance and widespread transcriptomic deregulation. Upon replisome depletion, transcriptional deregulation of genes and their hosted transposable elements (TEs) is positively correlated. Co-upregulation of genes and TEs is associated with the presence of periodic A_n_/T_n_ clusters (PATCs), which are known to license gene expression in *Caenorhabditis*^57,58^. Similarly, we demonstrated that in a mammalian system with deficient replisome-mediated histone recycling, gene upregulation is also related to the upregulation of overlapping or neighboring TEs. These results demonstrate that genes overlapping with TEs carrying licensing sequences are particularly vulnerable to replisome mutations.

## Results

### The disruption of replisome-mediated histone recycling impacts *C. elegans* morphology and fertility transgenerationally

Multiple sequence alignments and structural predictions revealed conservation of the amino acid residues of *C. elegans* MCM-2, POLA-1, and POLE-3/POLE-4 dimer, and supported their potential to impact histone interactions, as previously shown (Figures 1B and S1 and Tables S1-S3)^1,12,20^. Thus, to investigate the role of replisome mutations *in vivo*, we generated and used *C. elegans* strains harboring the following mutations:*pola-1(mj635)* (F75A & Y64A) and *mcm-2(mj632)* (Y57A & Y66A) mutants, equivalent to the mammalian POLA-1-2A and MCM2-2A mutations, respectively^1,12^ ; the Polε mutant, a double mutant combining *pole-3(mj630)* (F49A) and *pole-4(mj636)* (F69A) single amino acid substitutions; and a quadruple mutant, combining all aforementioned mutations (Figure 1B).

We next addressed the phenotypic impact of these replisome mutations. We tested for a mortal germline (Mrt) phenotype, where fertility decreases transgenerationally, a phenotype commonly associated with disrupted epigenetic landscape^59–63^. *mcm-2* and *pola-1* single, as well as the *pole-3*; *pole-4* double mutants exhibited a temperature-dependent Mrt phenotype when grown at 25℃ (Figures 1C and S2A), but not when grown at 20℃ (Figure 1C and Table S4). The progressive decline in fertility is rescued by transferring surviving lineages previously grown at 25℃ to 20℃, demonstrating the reversibility of this phenotype (Figure 1C). Other visible phenotypes recurrently emerge in the quadruple mutant, including vulval bursting, dumpy worms, a higher incidence of males and temperature-independent Mrt (Figures 1D and S2B).

Given that disruption of replisome components can lead to genomic instability^23,24,64–67^, we tested for accumulation of novel mutations in the above-described strains, which could account for the observed phenotypes. We sequenced the genomes of replisome mutants and found no accumulation of mutations compared to wild type (WT; Figure S3). These results reveal the phenotypic consequences of disrupting replisome-histone interactions *in vivo*. The reversibility of the Mrt phenotype and the lack of additional genomic mutations in the mutants indicate that these defects may be epigenetic in origin.

### Replisome mutants exhibit widespread transcriptional deregulation

To understand if the observed phenotypic impact is associated with transcriptomic changes, we performed mRNA-seq on young adult animals. We found that *mcm-2(mj632)* and *pola-1(mj635)* replisome mutants show widespread deregulation of gene expression, each with over 9,200 differentially expressed genes (DEGs) using a 5% FDR and at least two-fold change threshold (Figure S4A, and data S1-S2). The majority of up-(3,833) and downregulated (4,514) DEGs are shared between *mcm-2(mj632)* and *pola-1(mj635)* (Figure 2A). *pole-3 (mj630); pole-4 (mj636)* double mutants showed, surprisingly, a more limited impact on gene expression, with 1,509 DEGs (Figures 2A and S4A and data S3).

**Figure 2.**
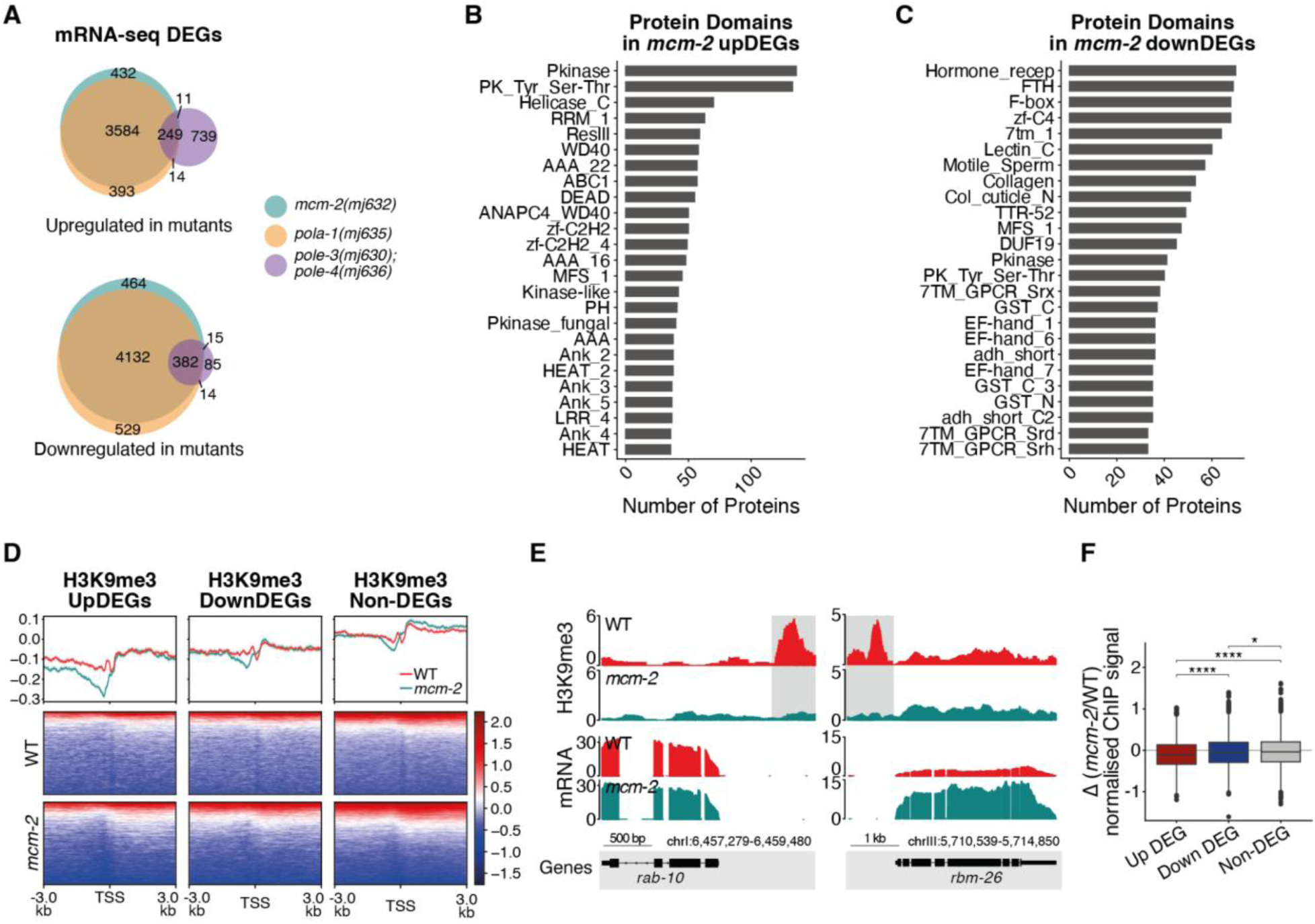
Replisome mutants exhibit widespread transcriptional deregulation. **(A)** mRNA-sequencing results showing the number of differentially expressed genes (DEGs) shared across the different mutants. *n=*3 biological replicates per strain for N2, *mcm-2(mj632), pola-1(mj635)* and *pole-3(mj630); pole-4(mj636)* and *n=4* for *pola-1(mj635)*. DEGs defined as those genes whose FDR < 0.05 and |log2 fold change| > 1. **(B-C)** Top 25 most common protein domains found in the *mcm-2(mj632)* up-**(B)** and down-DEGs **(C)**. **(D)** Metagene plots for H3K9me3 signal in N2 and *mcm-2(mj632)* ±3kb around the TSS of up/downregulated DEGs and non-deregulated genes (non-DEGs). ChIP-Seq signal is shown as the z-score of the log2 scaled BEADS-normalized signal. *n*=2 biological replicates per strain for H3K9me3 ChIP-Seq. **(E)** Genome tracks showing the mRNA-Seq (in counts per million) and H3K9me3 ChIP-seq (BEADS-normalized) normalized reads for two example genes, showing the decrease in relative H3K9me3 levels upstream of the TSS (highlighted in grey). **(F)** The magnitude of the difference in normalized H3K9me3 ChIP-Seq signal, between *mcm-2* and wild-type, in the 1kb directly upstream of the TSS of the gene sets. Signal shown as average delta z-score of the log2 scaled. P-values calculated using a two-sided Wilcoxon rank sum test Bonferroni-Holm correction. **** represents p<0.0001, *p<0.05, ns p≥0.05.

The deregulated genes are largely protein coding (Figure S4B), including genes associated with protein-binding activities and other regulatory functions, such as those implicated in post-transcriptional histone modifications and sRNA pathway factors (Figure S4C and data S4). This suggests that the replisome mutations result in deregulation of factors that themselves control gene expression at transcriptional and post-transcriptional levels. The DEGs are enriched in protein domains such as G-protein-coupled receptors (GPCRs), the F-box gene family (with F-box and FTH domains), kinases, zinc finger and EF finger domains, often associated with large, highly diverse, fast-evolving gene families (Figures 2B-C, and S4D-E)^68–79^. Using more stringent thresholds (1% FDR and at least two-fold change in expression) did not substantially affect neither the number of DEGs, nor the domain enrichments (Figure S5).

Next, we explored whether these transcriptional changes are associated with alterations in the chromatin landscape. H3K9me3 is a constitutive heterochromatin modification associated with gene repression^80,81^. H3K27me3 in *C. elegans* colocalizes with both constitutive and facultative heterochromatin^80,81^. On the other hand, the modification H3K4me3 is associated with active transcription and increased chromatin accessibility^80–89^. We performed ChIP-Seq for H3, H3K9me3, H3K27me3 and H3K4me3 in young adult wild-type and replisome mutant animals.

The gene bodies of upregulated DEGs did not show a change in the distribution of H3K9me3, instead showing a similar pattern as downregulated DEGs (Figures S6A-D). In *mcm-2* mutants, we do, however, observe a mild but significant decrease of this modification in regions 1kb upstream of the transcription start site (TSS) in upregulated DEGs, and to a lesser extent in downregulated DEGs and non-DEGs (Figures 2D-F; p-values for the difference in normalized ChIP-Seq signal between WT and *mcm-2* in upregulated DEGs: 5E-15, downregulated DEGs: 9E-4, non-DEGs: 0.0115). In *pola-1,* but not in *pole-3; pole-4* mutants, a similar decrease is observed in upregulated DEGs (Figure S6E-G). This decrease does not necessarily coincide with the annotated promoter or enhancers of the gene (Figure S7). Surprisingly, the decrease in H3K9me3 upstream of the TSS of upregulated genes in *mcm-2* and *pola-1* mutants is accompanied by a clear decrease in H3K4me3 distributed around the TSS (Figures S8A-B). Additionally, we did not observe any strong changes in the distribution of H3K27me3 across the gene bodies of neither DEGs nor non-DEGs (Figure S8C-D). In the case of the *pole-3(mj630); pole-4(mj636)* double mutant, we did not observe clear changes in any chromatin modification (Figures S6F-G and S8). Besides these H3K9me3 changes near the TSS in *mcm-2* and *pola-1* mutants, we observed no global changes in the chromatin landscape across all protein-coding genes (Figure S9).

Altogether, we show that the disruption of replisome-mediated histone recycling leads to widespread transcriptional deregulation, without widespread chromatin imbalances. Therefore, alternative factors are likely underlying the transcriptional changes.

### Gene deregulation is closely associated with repeat deregulation

In the search for factors that could explain transcriptional differences across the replisome mutants, we observed that upregulated DEGs tend to be larger and have higher repeat content than downregulated and non-DEGs (Figures 3A and S10). This prompted us to investigate whether repeats would be transcriptionally deregulated in *C. elegans* mutants. *mcm-2(mj632)* and *pola-1(mj635)* mutants showed widespread and largely overlapping repeat element deregulation, particularly upregulation (Figures 3B-E and data S5-S7). Additionally, the repeats located within upregulated genes tend to show a slightly lower H3K9me3 distribution in *mcm-2* and *pola-1* mutants, compared to a randomly selected set of repeats (Figure S11). Our results are in agreement with previous research in mammalian models that has shown that the disruption between MCM2 or POLA1 and histone interactions leads to TE activation associated with a modest H3K9me3 decrease^2,12^.

**Figure 3.**
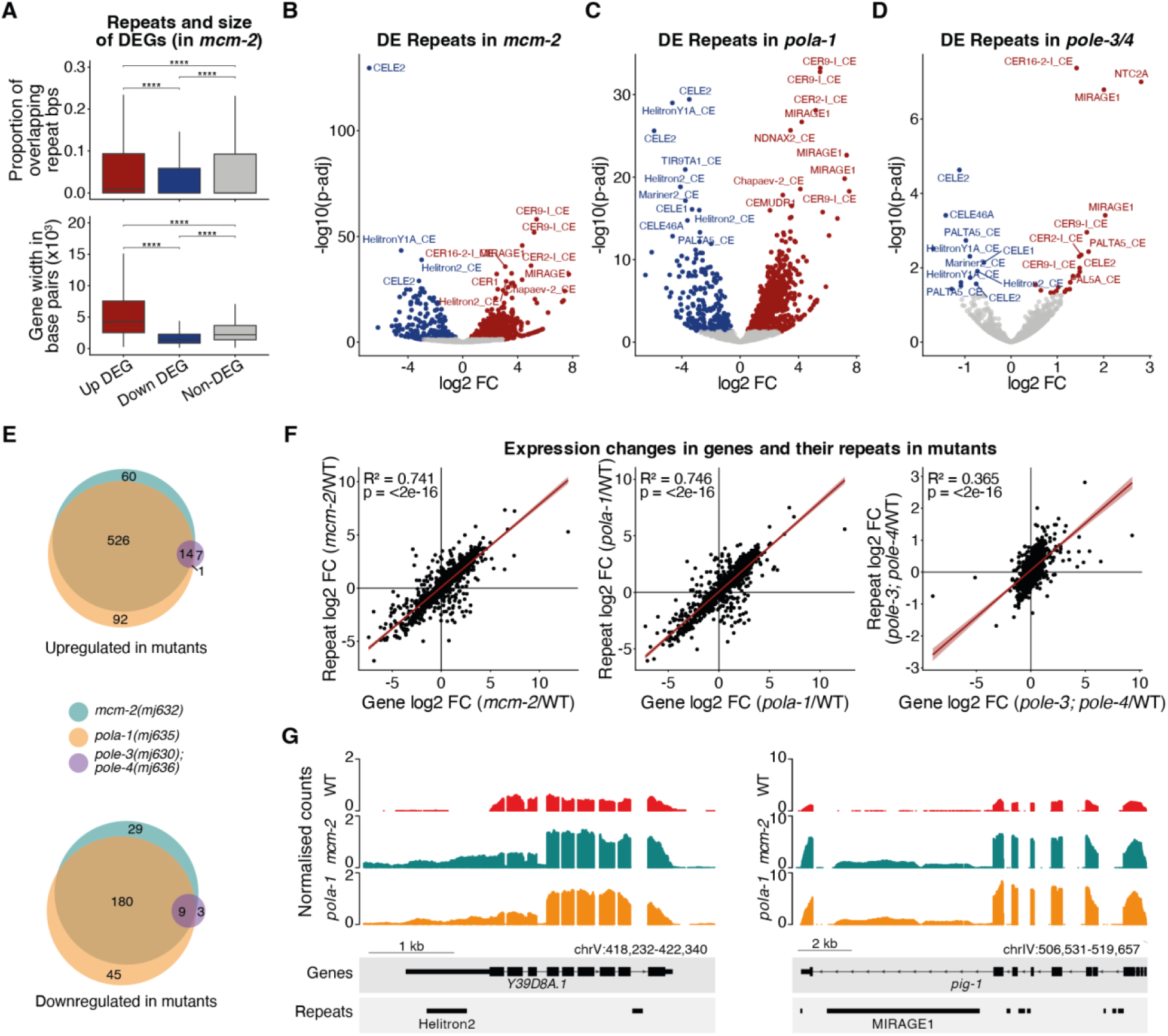
Gene deregulation is closely linked to TE deregulation. **(A)** Upper: Proportion of the gene body of up/downregulated DEGs and non-deregulated genes (non-DEGs) overlapping with repeats. Lower: Gene body length of up/downregulated DEGs and non-DEGs. P-values calculated using a two-sided Wilcoxon rank sum test with Bonferroni-Holm correction. **** represents p<0.0001. **(B-D)** Volcano plots showing the deregulation of single repeat loci in mRNA-sequencing data from *mcm-2(mj632)* **(B)**, *pola-1(mj635)* **(C)**, and *pole-3(mj630); pole-4(mj636)* **(D)**. Differentially expressed repeat loci defined as those whose FDR < 0.05. FC, fold change. **(E)** Number of differentially expressed repeats shared across the different mutants. *n=*3 biological replicates per strain for N2, *mcm-2(mj632), pola-1(mj635)* and *pole-3(mj630); pole-4(mj636)* and *n=4* for *pola-1(mj635)*. **(F)** Correlation between the average log2 fold change (FC) of the repeats overlapping a gene and the log2 FC of the gene across the three mutants. **(G)** Genome tracks showing gene and repeat coregulation (SQuIRE-normalized reads are shown).

We found that the changes in gene expression were positively correlated with the transcriptional deregulation of repeats contained within their gene body (Figures 3F-G). In agreement with the limited deregulation observed in both gene and repeat transcription in the *pole-3(mj630); pole-4(mj636)* double mutant, this correlation was weaker in this strain (Figures 3F). This correlation is much weaker in all mutants when repeats located within 5 kb of genes are included (Figure S12A), suggesting that TE deregulation is linked to the transcriptional changes of genes in close proximity.

### Transcriptional upregulation is dependent of TE-derived PATCs

To better understand repeat transcriptional deregulation in replisome mutants, we interrogated their identity. We found that the vast majority of deregulated repeats are TEs from the DNA and Helitron superfamilies (Figures 4A-B and S12B-C). Upregulated repeats in both *mcm-2(mj632)* and *pola-1(mj635)* tend to belong to TE families such as HelitronY1A, CELE2 and PALTTAA3 (Figure 4C). As with protein-coding genes (Figure S5), increasing the FDR threshold for calling differentially expressed repeats (DE-repeats) did not substantially impact their number and their identity (Figure S13).

**Figure 4.**
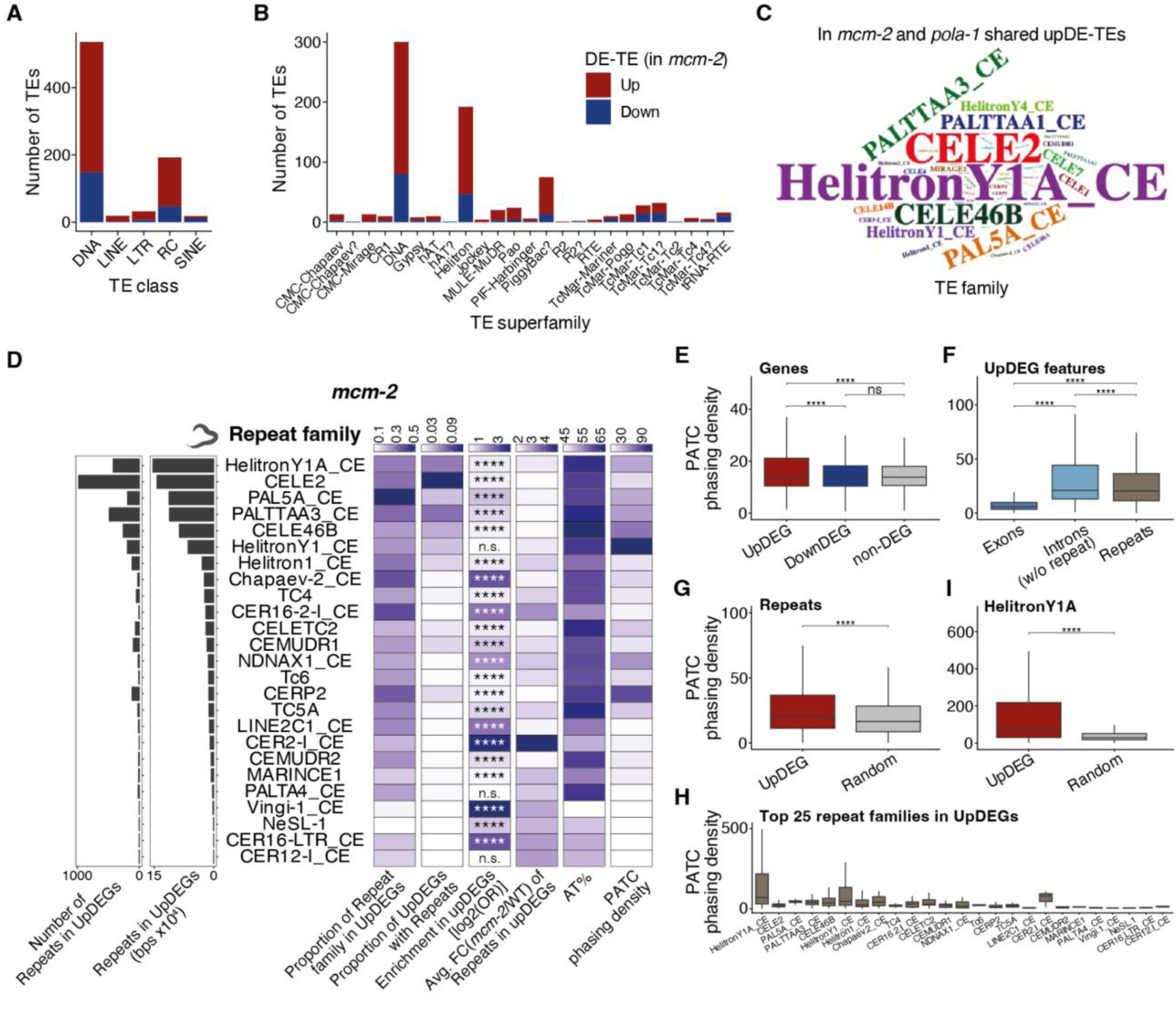
Characterization of repeat families abundant at upregulated genes in *mcm-2(mj632)*. **(A-B)** Deregulated TEs in mRNA-sequencing of *mcm-2(mj632)* mutants, by class **(A)** and superfamily **(B)**. **(C)** Wordcloud showing the most common families of upregulated TEs shared between *mcm-2(mj632)* and *pola-1(mj635)*. **(D)** Top 25 repeat families with log2 odds ratio >0 and highest average log2 fold change overlapping *mcm-2(mj632)* upregulated genes, sorted by bps of the repeat overlapping with upregulated genes. Columns show: number of repeat copies in upregulated genes per family, number of bases of repeat family in upregulated genes, proportion of the repeat family localized at upregulated genes, proportion of upregulated genes containing a copy of the repeat family, log2 odds ratio showing the enrichment and asterisks indicate the associated p-value significance of the enrichment calculated as described by Sheskin (2004^155^; **** represents p<0.0001 and ns p≥0.05), average log2 fold change of the members of the repeat family overlapping upregulated genes, AT percentage of the consensus sequence for the repeat family, and PATC phasing density for the consensus sequence of the repeat family. **(E)** Comparison of the PATC phasing density between up- and down-DEGs and non-DEGs. **(F)** PATC phasing density at exons, introns excluding repeats and repeats located at introns of upDEGs. **(G)** PATC phasing density of all repeats located within upregulated genes and a random set of repeats. **(H)** PATC phasing density by family of the top 25 enriched families shown in **(D)**. **(I)** PATC phasing density of HelitronY1A located within upregulated genes and a random set of HelitronY1A. Boxplots without fliers. P-values calculated using a two-sided Wilcoxon rank sum test with Bonferroni-Holm correction. **** represents p<0.0001, ns p≥0.05.

Next, we quantified the enrichment of specific TEs at upregulated DEGs in replisome mutants. We found that TE families such as HelitronY1A, CELE2, PAL5A and PALTTAA3 were enriched (Figures 4D and S12D-E). The members of the TE families which are contained within upregulated DEGs and are themselves upregulated, harbor AT-rich sequences. This correlation of upregulation and AT-richness was reminiscent of PATCs (Figures 4D and S12D-E). In *C. elegans*, PATCs are known to exist at intergenic regions and within introns of germline-expressed genes, protecting them from both sRNA and chromatin-related silencing^57,58,90^. This prompted us to evaluate PATC metrics in the family-consensus sequences of the most abundant upregulated repeats in upregulated DEGs and found that Helitron, PAL5A, CELE2, CELE46B and PALTTAA3 repeats showed prominent PATC signatures (Figures 4D and S12D-E).

We investigated whether the presence of PATC signatures correlated with the level of both gene and repeat transcriptional upregulation upon replisome mutation. We observed that upregulated DEGs in *mcm-2* and *pola-1* mutants have stronger PATC phasing densities than downregulated DEGs or non-DEGs (Figures 4E and S14). This PATC-signature is largely derived from their introns, consistent with PATC regulation^57,58^, and the repeats contained within them (Figures 4F and S14). Furthermore, repeats located within upregulated DEGs have stronger PATC signatures than a random set of repeats (Figures 4G and S14). We evaluated which repeat families contribute the most towards the overall PATC signal, and Helitrons, in particular HelitronY1A, had the most prominent PATC signatures of all enriched repeat families (Figures 4H, S14 and S15A). Additionally, HelitronY1A copies localized at upregulated DEGs have stronger PATC signatures than a random set of HelitronY1A located elsewhere in the genome (Figures 4I and S14).

This led us to evaluate the correlation between PATC and Helitron genome-wide abundance across nematode genomes. We observed a correlation between Helitron abundance and the amount of PATCs across nematode genomes, most prominently for the HelitronY1A family (Figures S15B). These observations are consistent with a recent study describing the emergence of PATCs from Helitrons^90^. Consistent with the localization of PATC elements^58^, these PATC-rich Helitron elements are mostly present in intergenic regions and within introns (Figure S15C).

Altogether, gene and repeat upregulation in replisome mutants are associated with the presence of TE-derived PATC-like sequences.

### Replisome perturbation leads to the deregulation of sRNA pathways

Gene expression in *C. elegans* is controlled, in part, through an extensive network of sRNA pathways, which involve the amplification of the initial sRNA signal through the production of secondary sRNAs, referred to as 22G-RNAs, from target mRNAs^45,91^. 22G-RNA levels are significantly changed in replisome mutants and most deregulated 22G-RNAs are shared between the *mcm-2* and *pola-1* mutants (Figures 5A-B, S16A and data S8-S10). However, there is an overall poor overlap between differential 22G-RNA production and deregulation of mRNA from which they originate and no correlation between mRNA fold change and 22G-RNA fold change (Figures 5C-D and S16B). Yet, some of the TE families enriched at upregulated DEGs, such as HelitronY1A and CELE2 are linked to 22G-RNA upregulation in *mcm-2* and *pola-1* mutants (Figure 5E). This might be suggestive of a link between PATC licensing and sRNA pathways as previously proposed^58^, potentially through the argonature CSR-1 associated with germline transcription licensing^92,93^. In fact, we observed that several sRNA pathway factors are upregulated in *mcm-2* and *pola-1* mutants (Figure 5F), suggesting complex deregulation of sRNA pathways.

**Figure 5.**
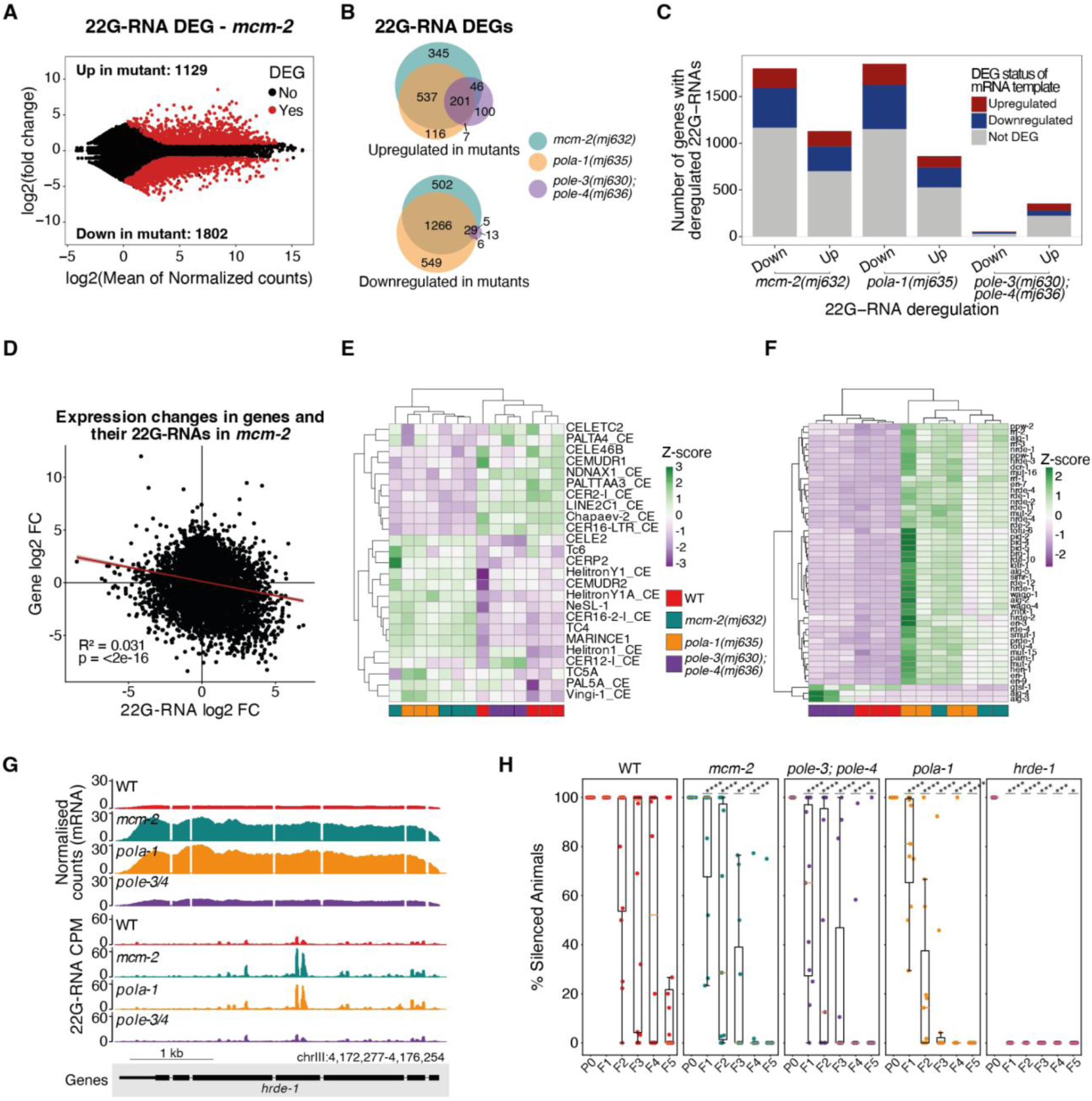
Replisome mutants show deregulation of sRNA pathways. **(A)** MA plot for 22G-RNAs mapping to protein-coding genes in *mcm-2(mj632)* mutants compared to wild-type. Genes with differential expression of mapped 22G-RNAs are shown in red, while genes without differentially expressed 22G-RNAs are shown in black. **(B)** Number of genes with differential levels of 22G-RNAs shared across the different mutants. *n=*4 biological replicates for N2 and *mcm-2(mj632)*, *n=*3 for *pola-1(mj635)* and *pole-3(mj630); pole-4(mj636).* **(C)** Number of genes with differential 22G-RNA levels overlapping with mRNA DEGs per mutant. **(D)** Correlation between the log2 fold change (FC) of 22G-RNAs and the mRNA FC of the gene they target in *mcm-2(mj632)*. **(E)** Heatmap showing the relative 22G-RNA levels targeting repeat families per biological replicate per mutant. Here we show the same repeat families shown in Figure 4D. **(F)** Normalized mRNA counts of sRNA factors in replisome mutants. **(G)** Genome tracks showing changing 22G-RNA and mRNA levels at the sRNA factor *hrde-1*. **(H)** Proportion of worms per lineage per generation per strain maintaining the RNAi-induced *gfp* silencing. *n=*11 lineages per strain. P-values calculated with a two-tailed Fischer’s exact test. **** represents p<0.0001, * p<0.05 and ns p≥0.05.

The deregulation of 22G-RNAs was much more limited in *pole-3; pole-4* double mutants than in the other replisome mutants (Figures 5B and S16A), in agreement with a lack of changes of sRNA pathway factors (Figure 5F). Altogether, this suggests that the 22G-deregulation might occur downstream of the upregulation of factors involved in their production. This might occur in a self-reinforcing loop, as some sRNA factors exhibit both mRNA and 22G-deregulation (Figure 5G).

Next, we resorted to a *gfp* reporter for RNAi inheritance, which has been shown to be affected by 22G-RNA imbalances, amongst other sRNA and chromatin factors^33^. Surprisingly, all the replisome mutants exhibit deficient transgenerational inheritance of RNAi-induced reporter silencing, including *pole-3; pole-4* that showed weaker 22G-RNA defects (Figure 5H). The quadruple mutant also displayed deficient RNAi inheritance (Figure S16C).

Overall, our results show that the replisome mutations affect sRNA pathways and sRNA inheritance.

### Replisome-dependent gene and TE coregulation in mammals

We reasoned that repeat and gene coregulation would become apparent upon replisome disruption in other eukaryotes. To address this, we reanalyzed a previously published dataset generated from mouse embryonic stem cells (mESCs) with a MCM2-2A mutation^2^ equivalent to the *C. elegans* mutation used in this study. We identified 609 deregulated genes in the mutated mESCs (Figure 6A). Similarly to the *C. elegans* mutants, the deregulated genes were associated with protein-protein interactions, actin binding, transporters, extracellular matrix and cytoskeleton motor activities (Figure 6B) and contain domains associated with large, diverse and often rapidly evolving gene families such as immunoglobulins, protein kinases, and EF-fingers (Figure 6C)^94–103^.

**Figure 6.**
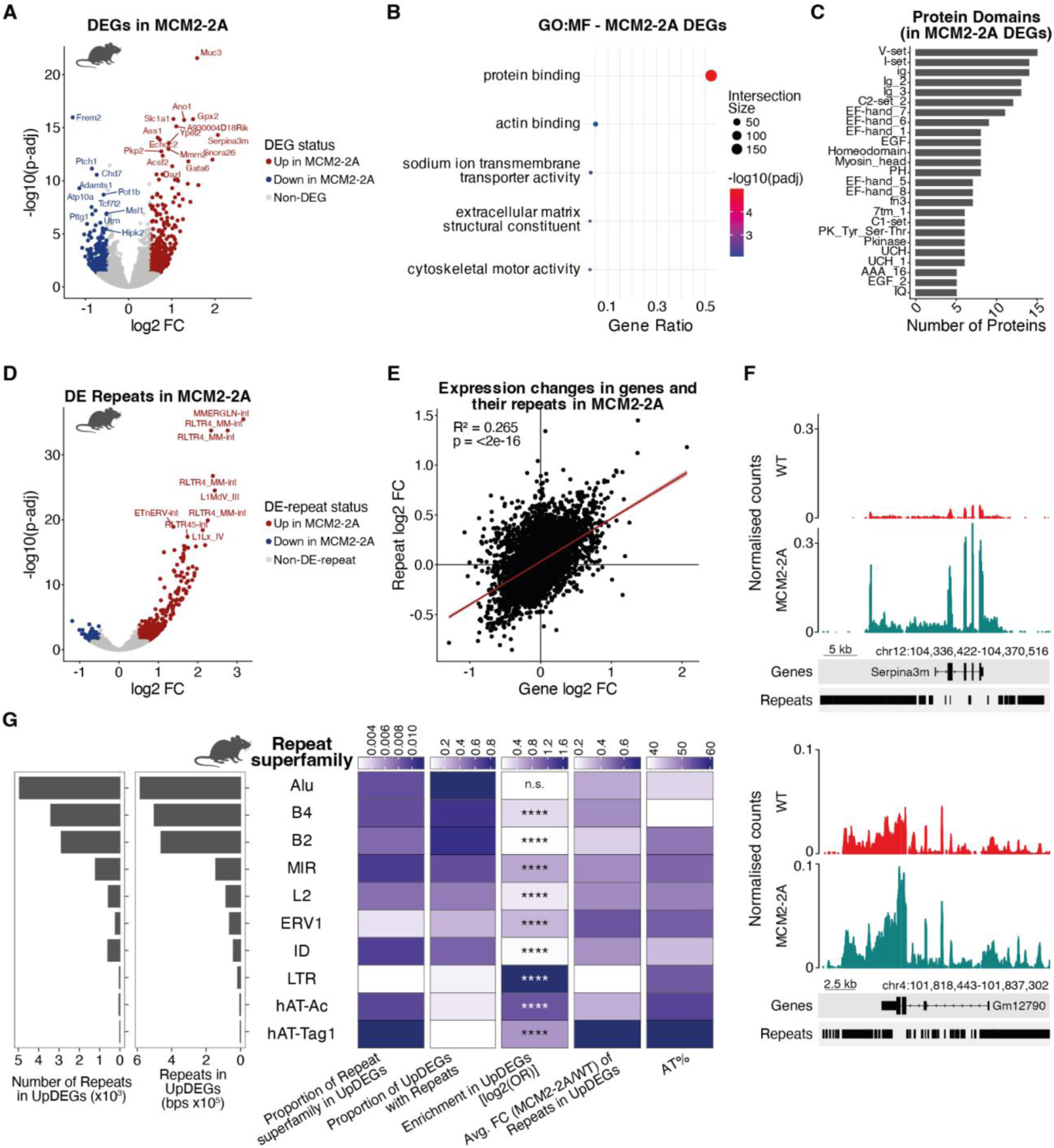
Gene and TE coregulation in MCM2-2A mESCs. **(A)** Volcano plot showing gene expression differences in MCM2-2A mESCs RNA-sequencing. *n=*15 for wild type and *n=10* for MCM2-2A. **(B)** Most common GO terms associated with differentially expressed genes (DEGs) in MCM2-2A. **(C)** Top 25 most common protein domains found in MCM2-2A DEGs. **(D)** Volcano plot showing deregulation of single repeat loci in mRNA-sequencing data from MCM2-2A mESCs. **(E)** Correlation between the average log2 fold change (FC) of the repeats overlapping a gene and the log2 FC of that gene. **(F)** Genome tracks showing gene and repeat coregulation (SQuIRE-normalized reads are shown). **(G)** Top 10 repeat superfamilies with log2 odds ratio >0 and highest average log2 fold change overlapping MCM2-2A mESC upregulated genes, sorted by bps of the repeat overlapping with upregulated genes. Columns show: number of repeat copies in upregulated genes per superfamily, number of bases of repeat superfamily in upregulated genes, proportion of the repeat superfamily localized at upregulated genes, proportion of upregulated genes containing a copy of the repeat superfamily, log2 odds ratio enrichment and significance, average log2 fold change of the members of the repeat superfamily overlapping upregulated genes, AT percentage of the consensus sequence for the repeat superfamily. **** represents p<0.0001 and ns p≥0.05.

Similar to *C. elegans,* previous research has shown that the MCM2-2A mutant mESCs exhibit widespread upregulation of repeat sequences concomitant with H3K9me3 decrease^2,12^. We observed upregulation predominantly of the L1 and ERVK superfamilies (Figure 6D and Figure S17A&B), as previously reported^2^. We found that, similarly to the *C. elegans* transcriptional deregulation in replisome mutants, there is a positive correlation between changes in gene and repeat expression, which applies to repeats contained within the gene body and, to a lesser extent, the regions up- and downstream of genes (+/-15 kb; Figures 6E-F and S17C).

We evaluated the repeat content of the upregulated DEGs. Interestingly, these upregulated genes were not enriched for the most commonly upregulated superfamilies. Instead, we found that upregulated genes are enriched in SINE elements, such as B2 and B4, and endogenous retrovirus (ERV) superfamily ERV1 (Figure 6G). Similar to the repeats enriched in *C. elegans* upregulated DEGs, these repeats are upregulated themselves and have relatively high AT-contents (Figure 6G). Additionally, the regions adjacent to the upregulated genes (+/-15 kb) are enriched for other upregulated ERV superfamilies, including ERVL-MaLR, ERVK, ERVL and ERV1 (Figure S17D). ERV and B2 element activation has previously been demonstrated to allow for the *cis*-activation of nearby genes and alter the local chromatin architecture^104–115^.

Altogether, these results reveal that the coordinated transcriptional response of TEs and their host genes upon replisome disruption is conserved in mammals.

## Discussion

Replisome components have been identified as crucial for the maintenance of the chromatin landscape through the cell cycle via the recycling of parental histones^1,2,4,6,8,10,12,13,15,20^. Here, we found specific genomic elements exhibiting sensitivity to impaired replisome-mediated histone recycling. Our study is the first to show, in a whole animal, how replisome perturbation affects the transcriptional landscape and the phenotype.

Intriguingly, the widespread transcriptional and sRNA deregulation (Figures 2A and 5A-B) was decoupled from widespread chromatin deregulation (Figure S9). In both mammalian cell lines and yeast models disrupting the interactions between replisome factors and histones leads to altered histone PTMs immediately after replication^1,12,25^, but the duration of these effects is not long lasting^2,116^. For example, in mammalian MCM2-2A mutant mESCs, the H3K4me3 landscape was completely restored within 3h before the cells had undergone mitosis. Furthermore, although through a slower process, H3K27me3 is also largely restored, regardless of the strand bias of parental histone inheritance^2^.

*C. elegans* adults contain a mixture of a differentiated post-mitotic soma and proliferative germline^117,118^, with an abundance of cell lineages with different gene regulatory programmes^119^. As such, most modest temporal changes in chromatin landscapes of replicative germline cells are likely diluted, as the chromatin signals come from a combination of different cell identities at different stages of the cell cycle. With the data available, we cannot exclude the possibility of time- or cell type-specific chromatin modification imbalances that start the transcriptional deregulation observed in the *C. elegans* replisome mutants, which then are further amplified through other regulatory mechanisms, such as sRNA- and PATC-mediated regulation. Similarly to what has been reported in mammalian and yeast models, these imbalances would likely be temporal and modest in nature, and, as such, hard to detect in a whole organism system. Additionally, given that certain transcriptional and post-transcriptional regulators are themselves affected by replisome mutations (Figures 5F and S4C), including those associated with sRNA pathways and chromatin modifications, it is likely that the transcriptional deregulation occurs, at least in part, indirectly from replisome-mediated histone deposition.

Interestingly, the *pole-3(mj630); pole-4(mj636)* mutant exhibits strong Mrt and deficient RNAi inheritance phenotypes (Figures 1C and 5H) despite a mild gene and sRNA deregulation (Figures 2A and 5B). These results are in agreement with previous work on POLE4-depleted mESCs which exhibit only limited gene and repeat deregulation^120^. Given published work on POLE-3 and POLE-4 homologs, there are three lines of evidence that could help explain the striking phenotypic defects in absence of strong transcriptional deregulation in *pole-3; pole-4*. First, structural studies in yeast have shown that, in addition to their role in parental histone recycling, POLE-3 and POLE-4 homologues play a structural role in the Polε holoenzyme assembly^19^. Second, mutation of *pole-3* and *pole-4* homologs in human cells affects Polε processivity and loading of PCNA^121^. Third, in mice, *pole-4* homolog mutation reduces origin activation and the loading of Polε to origins of replication^23^. Overall, POLE-3 and POLE-4 homologs have structural roles in the context of Polε complex and in replication, beyond the context of parental histone recycling, which could potentially lead to a strong phenotypic impact in the absence of transcriptional changes. Further studies on replication progress would be warranted to evaluate the full impact of these mutations *in vivo*.

Our analysis revealed a set of genes particularly prone to activation upon replisome perturbation (Figure 2), correlating with depletion in the H3K9me3 distributed directly upstream of the TSS (Figure 2). Upon replisome mutation, gene upregulation in both nematode and mouse is associated with the upregulation of specific TEs with known regulatory roles^90,105,106,111,112,122^, predominantly HelitronY1A and CELE2 TEs in the case of *C. elegans* (Figure 4), and B2 SINEs and ERV elements in the case of *Mus musculus* (Figure 6).

The upregulated DEGs in *C. elegans* are enriched in PATC-rich TEs, predominantly HelitronY1A elements. PATCs, in addition to being AT-rich (Figure 4), are characterized by low levels of H3K9me3 whilst occurring preferentially on genes located within heterochromatin regions of the genome^58^ and can act as insulators^90^. Thus, we propose that the presence of TE-derived PATCs allows the upregulated genes to be poised for activation. In this scenario, the presence of TE-derived transcriptional licensing sequences could allow for gene-repeat transcriptional co-upregulation when chromatin inheritance is disrupted.

In mice, both B2 SINE and ERV element repression is dependent on H3K9me3^108–111,114,115,123–126^. Additionally, H3K9me3 depletion at B2 SINE elements has been shown to result in aberrant CTCF binding, altering chromatin architecture, and their function as chromatin insulators. In addition, they can act as aberrant gene enhancers^106,109,110,127^. B2 SINE activation has been implicated in neuronal responses to stimuli^128^ and B2 RNA acts as a regulator of stress responses^129,130^. Similarly, the derepression of ERV elements has been associated with enhancer activity^105,107,108,111,112,114,115^, production of chimeric transcripts^114^ and chromatin architecture remodeling^107,108^. This TE-mediated gene transcriptional activation explains the coregulation of gene and TE transcription we observed in both mouse and worm (Figures 3 and 6). Considering that in both organisms H3K9me3 is maintained through “read and write” mechanisms^81,131,132^, it is likely that the sensitivity of these genes to deficient replisome-mediated histone recycling arises from disrupted inheritance of H3K9me3-labelled histones. This process may reflect a host silencing mechanism that controls spurious TE-driven transcriptional licensing of specific gene families. However, it is still unclear if TE upregulation upon replisome disruption is a cause or consequence of the upregulation of their neighboring or overlapping host genes.

sRNA pathways represent another aspect in this deregulation. In the case of *C. elegans*, the link between disrupted replisome-mediated chromatin inheritance and sRNA appears to occur through two processes. On the one hand, the replisome mutants exhibit transcriptional deregulation of multiple components of sRNA pathways (Figure 5), suggesting that sRNA deregulation is a downstream consequence. On the other hand, the increase of 22G-RNAs at TEs enriched in upregulated genes (Figure 5), such as HelitronY1A and CELE2, hints to a role for sRNAs in the transcriptional licensing underlying the upregulation in replisome mutants. *C. elegans* CSR-1 coupled 22G-RNAs are known to license gene expression^92,93^. We hypothesize that an increase of CSR-1 mediated 22G-RNAs might further potentiate the upregulation mediated by TE-derived licensing factors.

In mouse, ERV activation upon reduction of H3K9me3 leads to the production of enhancer RNAs (eRNAs) which promotes the transcriptional activation of nearby genes^133–135^, supporting a link between TE deregulation and non-coding RNA regulation. We propose that in the context of deficient replisome-mediated histone recycling mESC, the production of eRNAs might play a role similar to *C. elegans* CSR-1 22G-RNAs in amplifying the gene activation. Further characterization of the mESC MCM2-2A non-coding RNA regulatory landscape will be warranted to evaluate this connection.

In addition to the co-regulation of TEs and protein-coding genes, we find a commonality between worm and mouse regarding the identity of the affected genes. Our protein domain analyses revealed that the genes affected in both mice and *C. elegans* have domains from multi-copy gene families, including F-box families, GPCRs, protein kinases, and EF-hand proteins (Figures 2 and 6), which are implicated in responses to stress and environmental stimuli, in addition to being often rapidly evolving^68,69,73–79,94,95,97–99,136–154^. The co-occurrence of TEs with transcriptional licensing potential with highly diverse gene families, suggest that modulation of these genes could influence how animals react and adapt to their environment.

These findings underscore the impact of replisome deregulation in the phenotype and in transcriptional regulation in a multicellular organism. In addition, our work highlights that genes particularly susceptible to being deregulated upon perturbed replisome function tend to contain similar domains across animals. This susceptibility likely derives from the enrichment in AT-rich TEs that promote transcriptional licensing and remodeling of the chromatin structure. Furthermore, they hint at a mechanism allowing certain gene families, with potential adaptive roles, to be poised for activation upon the lack of an inherited repressive signal. This could provide a mechanistic basis for a role for TEI in rapid adaptation and driving evolution.

### Limitations of the study

The *C. elegans* sequencing data used in this study was obtained using the whole body of young adult worms, as such, it is not possible to dissect the tissues or cell lineages contributing to the deregulation, or whether these changes are homogenous across the entire animal. Furthermore, the ChIP-Seq quantification of this data is done in relative terms in comparison to the genome wide signal of each sample, no conclusions in terms of the absolute values of the variation in the modification might be derived from this data. The RNAi-inheritance assay was performed using a transgene, as such, it is not clear if the same effect would be observed in endogenous genes.

### Data and code availability

WGS, ChIP-Seq, RNA-seq and sRNA-Seq data is deposited at SRA at BioProject PRJNA1430787 and the associated GEO at GEO: GSE322636 and are publicly available. PyDESEQ2 tables for RefSeq gene expression, SQuIRE tables for TE expression and DeSeq2 tables for sRNA expression are available in the supplementary data. All original code has been deposited at GitHub at repository https://github.com/JuanCRueda/Replisome-dependent_customCode.

## Supporting information

Data S10. 22G-RNA DeSeq2 table in pole-3(mj630); pole-4(mj636).

Data S8. 22G-RNA DeSeq2 table in mcm-2(mj632).

Data S9. 22G-RNA DeSeq2 table in pola-1(mj635).

Data S1. PyDESEQ2 table in mcm-2(mj632).

Data S2. PyDESEQ2 table in pola-1(mj635).

Data S3. PyDESEQ2 table in pole-3(mj630); pole-4(mj636).

Data S4. GO terms associated with DEGs.

Data S5. SQuIRE table in mcm-2(mj632).

Data S6. SQuIRE table in pola-1(mj635).

Data S7. SQuIRE table in pole-3(mj630); pole-4(mj636).

## Acknowledgments

We are grateful to all the members of the Miska Lab for their feedback and input, especially Paula Milán-Rois and Bianca Pierattini. We thank Dr. Philip Zegerman for suggestions at initial stages of this project. We thank Prof. Julie Ahringer for her invaluable input and feedback throughout the project. We are thankful to Dr. Alex Appert for his support and training in performing ChIP-Seq. We thank Dr. Iva Tchasovnikarova and Dr. Larry Melidis for their input on this manuscript. We thank the Gurdon Institute media kitchen for their invaluable material support through the project. We thank the Gurdon Institute Bioinformatics Facility for access to their high-performance computing cluster.

## Author contributions

Conceptualization: JCRS, MVA, LL, GF, HSR

Data Curation: JCRS

Formal analysis: JCRS, MVA

Funding acquisition: EAM

Investigation: JCRS, LL, GF, HSR, CZ, ECS

Methodology: JCRS, MVA, LL, GF, HSR, CZ

Software: JCRS

Supervision: MVA, EAM

Visualization: JCRS, MVA

Writing - original draft: JCRS

Writing - review & editing: JCRS, MVA, HSR

## Methods

### *C. elegans* strain design and maintenance

*C. elegans* hermaphrodite animals were grown in NGM plates seeded with *Escherichia coli* HB101 at 20℃ unless otherwise specified^156^. The Bristol N2 strain was used as the wild type control. The single mutant strains were constructed via CRISPR-Cas9 using a previously described protocol^157^. The gRNA sequences 6 and the repair templates used can be found in Tables S5 and S6. Strain design and other analysis were aided by Wormbase resources^158^. All mutant strains combining multiple mutations were generated by crossing. All strains were outcrossed with *C. elegans* Bristol N2 before being used in any experiment. The *mcm-2(mj632)* was genotyped by PCR using OneTaq DNA Polymerase followed by restriction with ScaI-HF. *pola-1(mj635)* was genotyped by PCR followed by restriction using SfcI. *pole-4(mj636)* was genotyped by PCR followed by restriction with Cac8I. Finally, *pole-3(mj630)* was genotyped by qPCR using SYBR™ Green Universal Master Mix on a StepOne plus System using its default program. All primers used are in Table S7 and PCR conditions can be found in Table S8. A full list of the strains used in this study can be found in Table S9.

### Mutation design and modelling

The sequences of *C. elegans* orthologs for the mammalian MCM2, POLA1, POLE3 and POLE4 genes were obtained from the Alliance of Genomic Resources^159^. The amino acid sequences for the orthologs of these genes in *C. elegans*, *M. musculus*, *Homo sapiens* and *Saccharomyces cerevisiae* were aligned using Clustal Omega^160^ and the amino acids crucial for replisome-histone binding in POLA-1 and MCM-2, and those required for the dimerization between POLE-3 and POLE-4 were identified based on previous publications^5,13,20^.

The impact of the mutations was modelled using AlphaFold3 Server default settings^161^. In the case of MCM-2, the HBD (40-100aa) of both wild type and mutant proteins was used and their interactions with histones H3 (*C. elegans* HIS-2) and H4 (*C. elegans* HIS-67) were predicted. A similar analysis was performed for the HDB of POLA-1(50-110aa). In the case of POLE-3 and POLE-4, the entire Polε holoenzyme structure (with POLE-1 and POLE-2) in presence of histones H3 and H4 using both the wild type and mutant POLE-3 and POLE-4 was simulated. The dimerization between these two subunits, their binding to POLE-1 and the binding of the H3-H4 dimer to the different components of the holoenzyme were simulated.

All tridimensional structures were visualized using Open-Source PyMOL v2.5 (The PyMOL Molecular Graphics System, v2.5, Schrödinger, LLC)^162^.

### Mortal germline (Mrt) phenotyping

In order to evaluate if a strain exhibited a mortal germline (Mrt) phenotype, at least 10 lineages of each strain at either 20℃ or 25℃ were tested. For each lineage, 3 L4 stage worms (P0s) were picked and placed on a separate NGM plate seeded with *E. coli* HB101. The production of progeny was verified and from that progeny 3 further L4s were picked into a fresh plate. This was repeated until the lineage reached sterility or 15 generations from the P0s had elapsed.

For the rescue experiment, 3 L4s for any surviving lineage grown at 25℃ were picked at either F3, F5 or F10 generations and transferred to 20℃ and followed their fertility until reaching generation F15.

### Quadruple mutant phenotyping

The phenotypes of the quadruple mutant *mcm-2(mj632); pola-1(mj635); pole-3(mj630); pole-4(mj636)* were quantified in worm populations 2-4 generations after reviving from freezing. The total number of adults in the original plate was counted and classified by phenotype (either wild type-like, dumpy, male or bursted vulva) for the P0 generation. For the subsequent generations, single L4 worms were picked into individual plates and classified the adults from up to 5 plates aiming to count a similar number of worms in the wild type and quadruple-mutant strains.

### Whole-Genome Sequencing

Recently double outcrossed worms were used for whole-genome sequencing (WGS). For each replicate 3 L4 worms were picked into an individual plate and grown at 20℃ until most of the progeny reached adult stage. The plates were then washed with M9 buffer and then washed again 3 times with fresh M9 to reduce the amount of bacterial background. The worms were spun down and frozen at -80℃.

Total DNA was extracted using Qiagen DNeasy Blood and Tissue DNA Isolation Kit according to the manufacturer’s instructions. The DNA was tagmented, libraries prepared and sequenced by Novogene using their standard protocols. The DNA was sequenced to a 75x genome coverage.

Raw reads were processed according to nf-core’s Sarek pipeline^163,164^. The mutant samples and wild type controls were compared to the *C. elegans* reference genome WBCel235. Variants were called using DeepVariant with default settings^165^. Low confidence variants, as identified according to DeepVariant’s prediction model, were filtered out. Additional filtering was performed using VCFtools 0.1.16^166^ with options --minQ 30 --min-meanDP 15 --max-meanDP 200 --max-missing 0.9 and in some cases the filter --maf 0.1. Variants in the replisome mutants identical to those present in the wild type control were filtered out using BCFtools 1.2^167^ isec -O v. 4 or 5 replicates of each mutant were evaluated.

### Young adult *C. elegans* synchronization

Mixed *C. elegans* populations were washed with M9 buffer and centrifuged at 800G for 1 minute to collect worms. Then, they were resuspended in a 1ml bleaching buffer (1M NaOH and 1.5% NaClO) and incubated for 5min with shaking to destroy the adults and extract embryos. The solution was then diluted with 10ml of M9 buffer and centrifuged at 800G for 1 minute to remove the bleaching buffer and washed thrice with fresh M9 buffer. Embryos were resuspended in a 10ml M9 buffer and incubated for 24h at 20℃ with rotation to allow hatching in starvation conditions. Starved synchronized L1s were plated on an NGM plate seeded with *E. coli* HB101 and grown until a homogenous young adult population was obtained (approximately 72h). The synchronization was visually inspected.

### Total RNA extraction, sequencing and analysis

For all evaluated strains non-bottlenecked worms grown at 20℃ were used as starting populations. Synchronized young adults were washed 3 times with fresh M9 buffer to reduce bacterial contamination, spun down, resuspended in 400μL TRizol and frozen at -80℃. To extract the total RNA, the worms were lysed via 5 freeze-thaw cycles (37℃ for 5min followed by liquid nitrogen for 30s) and the RNA was separated through a TRizol-chloroform phase separation. The RNA was treated using DNAse I according to the manufacturer’s instructions. Afterwards, the RNA was purified one more time using a TRizol-chloroform phase separation. Library preparation and sequencing was performed by Novogene using their standard protocols with polyA enrichment (6Gb of raw data per sample).

For the differential expression analysis of canonical genes, reads were mapped to the WBCel235 genome and normalized transcript counts were obtained using the default tools and settings of the nf-core RNA-Seq pipeline^168^. Principal component analysis (PCA) was performed for both all genes and the 100 most expressed genes using SkLearn 1.6.0^169^. Low-quality replicates and outliers were dropped, ensuring to keep at least three biological replicates per strain. The differential expressed analysis was performed with 3 or 4 replicates of each strain; this was done with PyDESEQ2^170^ with default settings. For each mutant the set of genes given the classification of upregulated was defined as those genes whose FDR < 0.05 and log2 fold change > 1 at each particular mutant. Similarly, downregulated genes were defined as those whose FDR < 0.05 and log2 fold change < -1. A shared set of non-deregulated genes (non-DEGs) was defined as those expressed genes (at least one transcript attributed to the gene at any of the samples), which did not meet the definition of up- or downregulated gene in any of the mutants.

The differential expression analysis for repeats was performed using SQuIRE 0.9.9^171^ on the same biological replicates using its recommended data preprocessing. A previously published TE annotation was used^172^. BigWigs were generated using SQuIRE draw. Upregulated repeats were defined as those repeats whose FDR < 0.05 and log2 fold change > 0 at each particular mutant. Similarly, downregulated repeats were defined as those whose FDR < 0.05 and log2 fold change < 0.

MCM2-2A mESC RNA-Seq data was downloaded from the gene expression omnibus (GEO, accession number: GSM4670082)^2^ and analyzed following the same pipeline as described above, mapping to the mm39 genome (annotation: GCF_000001635.27-RS_2024_02). Given the abundance of biological replicates (15 for WT and 10 for MCM2-2A), more permissive DEG definitions were used (log2 fold change > 0.5 and FDR <0.05 for upregulated, log2 fold change < -0.5 and FDR <0.05 for downregulated).

### Protein domain analysis of deregulated genes

The protein-coding sequences of differentially expressed genes were extracted from the whole proteome FASTA file retrieved from WormBase (release: WS298)^158^. These protein sequences were used as input for hmmsearch against the Pfam database Pfam-A.hmm (version 3.1b2, February 2015), with options -E 0.001 --nobias^173^. Most common protein domains in these proteins were plotted on an R framework^174^, using the tidyverse package^175^. When one protein had multiple protein domains of the same type, only one of the domains was counted.

### ChIP-Seq and analysis

The ChIP-Seq procedure followed a previously published protocol^88,176^ using synchronized young adults obtained from populations 4-6 generations after outcrossing. The antibodies used can be found in Table S10. In short, worm pellets were ground on a metallic grinder ensuring that nuclei were kept intact. The crosslinking was performed in 40ml 1XPBS containing 1% formaldehyde for 8 minutes at room temperature with shaking. The reaction was quenched by adding 4.6 ml of 1.25M glycine and incubated for 8 minutes at room temperature with shaking and washed twice with PBS 1X with protease inhibitors (PI). Samples were washed once in FA buffer (50 mM Hepes/KOH pH 7.5, 1 mM EDTA, 1% Triton X-100, 0.1% sodium deoxycholate, and 150 mM NaCl) with PI and sonicated on a Biotuptor Pico (Diagenode) for 25 cycles (30s on/off). A 30µL aliquot was taken to be used as input. The chromatin extracts were centrifuged (maximum speed, 15 minutes, 4 °C), the supernatants separated and snap frozen.

The pulldowns were performed by adding 2µg of antibody and incubating overnight at 4 °C with rotation. 40µL of Dynabeads Protein A were washed twice in 1mL of FA+PI and incubated in FA+PI (with 1% BSA and 10µL of tRNA) overnight at 4 °C with rotation. The beads were once again washed twice again with FA+PI and resuspended in 30µL FA+PI and added to the chromatin extracts and incubated for 2 hours at 4 °C with rotation. The beads were washed twice in FA+PI, once in FA (500 mM NaCl), once in FA (1 M NaCl), once in TEL buffer (0.25 M LiCl, 1% IGEPAL, 1% sodium deoxycholate, 1 mM EDTA, 10 mM Tris-HCl pH 8) and twice in TE pH8. The pulldowns were eluted twice in 60µL of ChIP elution buffer (1.275ml of TE pH8, 150ul of SDS10%, 75ul of NaCl 5M) by incubating the beads at 65°C for 15 minutes with shaking. Both pulldowns and inputs were de-crosslinked by adding 2µL of RNase and incubated at 37°C for 1.5 hours and 1.5µL of proteinase K and incubated overnight at 65°C. The DNA was purified using the PureLink™ PCR Purification Kit.

H3K9me3 libraries were prepared using NEBNext® Ultra™ II DNA Library Prep Kit and sequenced with an Illumina NovaSeq 6000 (Gurdon Institute sequencing facility). The rest of the libraries were prepared and sequenced by Novogene. All libraries were sequenced pair-ended with a depth of 20M reads.

Adapter sequences were removed using Cutadapt 1.18^177^, quality control was performed using FastQC 0.11.9 and reads were mapped to the WBCel235 using the MEM implementation of the Burrows-Wheeler Aligner BWA 0.7.17-r1188^178^. Low-quality reads (MAPQ<10), secondary alignments and non-unique mappers were filtered out using Samtools 1.10^179^. Duplicate reads were removed using Picard MarkDuplicates 3.1.0-3 with the --REMOVE_DUPLICATES option. Normalized ChIP-Seq coverage tracks were produced by the BEADS algorithm^180^ using summed inputs.

ChIP-Seq coverage tracks from biological replicates were averaged using WiggleTools^181^. Global chromatin modification changes were estimated by dividing the replisome mutant ChIP-Seq coverage track by its corresponding wild type track using DeepTools^182^ bigwigCompare -o ratio. The resulting genome tracks were mapped to either the body (for H3, H3K9me3 and H3K27me3) or ±500bp around the TSS of all protein coding genes using DeepTools computeMatrix (with options scale-regions --missingDataAsZero -m 10000 -b 0 -a 0 -bs 10 -p 18 for gene body; reference-point --missingDataAsZero --referencePoint TSS -b 500 -a 500 -bs 10 -p 18 for TSS). And the average signal for each gene was calculated and compared.

For metagene plots, averaged beads-normalized coverage tracks were log2 scaled and z-scored. Metagene matrices were produced using DeepTools^182^ computeMatrix (with options scale-regions --missingDataAsZero -m 10000 -b 10000 -a 10000 -bs 10 -p 18 for gene body metagenes; reference-point --missingDataAsZero --referencePoint TSS -b 3000 -a 3000 -bs 10 -p 18 for metagenes around the TSS; reference-point --missingDataAsZero -b 300 -a 300 -bs 10 -p 18 --referencePoint center for the promoter and enhancer metagenes and reference-point --missingDataAsZero -b 2000 -a 2000 -bs 10 -p 18 --referencePoint center for TE metagenes). The metagene plots were done using DeepTools plotProfile and plotHeatmap. For the promoter and enhancer metagenes, the Ahringer’s laboratory *C. elegans* Regulatory Atlas’ annotation^183^ was used for the genes associated with a known promoter or enhancer. The genes without an annotated promoter or enhancer were excluded from this analysis. The differences in patterns of chromatin modifications were estimated with the delta of the z-score between replisome mutants and their corresponding wild type control.

### Gene and TE coregulation and enrichment

The proportion of the gene covered in repeats was estimated using a custom Python script (available in GitHub) by summing the number of bases in each gene and normalizing this number to the total size of the gene body. The coregulation was estimated through a custom Python script (available in GitHub) by obtaining the lists of expressed repeats (defined as those having at least one read mapped to them) overlapping at least 1 bp with any expressed gene. The mean of the Log2 fold change of the overlapping repeats for each gene was plotted against the Log2 fold change of that particular gene and a linear regression estimated using SciPy’s stats linregress function^184^. The enrichment was estimated by calculating using a custom Python script (available in GitHub), the odds ratio between the odds of upregulated genes containing any specific repeat family (defined as the total number of bases of that repeat family inside upregulated genes normalized by the total number of bases of upregulated genes) and the odds of non differentially expressed genes containing the same repeat family. The p-value for the enrichment was calculated as described by Sheskin (2004)^155^.

### PATCs metrics calculation

The PATC phasing density for *C. elegans* genes, their overlapping TEs and equivalent sets of random TEs was calculated using WormBuilder.org PATC app with default settings^57^. PATC phasing density for the TE family consensus sequences (obtained from curated DFAM entries for *C. elegans*^185^; were calculated with the PATC algorithm software available at https://wormbuilder.org/patc/, with default settings except the bin size, which was defined at 10,000 bp. PATC metrics for distinct bins of the same sequence were combined as follows: bases above threshold were added together, while phasing frequency and phasing density were averaged. For PATC analysis of entire worm genomes^186^ a bin size of 1,000,000 was used and the PATC metrics were combined as above. The more fragmented genomes from this analysis (> 5000 scaffolds) were excluded. New repeat annotations were produced for these nematode genomes using RepeatMasker v4.1.2-p1^187^ with options -e rmblast -no_is -a, and the curated repeat library for *C. elegans* from DFAM. Results were plotted on an R framework^174^ using the tidyverse^175^, and ggrepel^188^ libraries.

### Small RNA sequencing

Aliquots of the total RNA used for sequencing were treated with RppH according to the manufacturer’s instructions to enrich for 22G-RNAs^189^. Library preparation and sequencing was performed by Novogene using their standard sRNA-Seq protocols (10M reads per replicate). The data was analyzed following a previously published protocol^176^ using 3 or 4 replicates per strain. In addition to the previously published analytical workflow, BAM files with 22G-RNA reads mapped to WBCel235/Ce11 genome were overlapped with repeats using featureCounts v2.0.0^190^ with options -t exon -M. The repeat annotation (for Ce11) used was the same as that used above for SQuIRE analysis.

### RNAi inheritance experiment

GFP-expressing worms (allele *mjIs31[pie-1::gfp::h2b]* II)^33^ were crossed into the replisome-mutant strains. The *gfp* gene was silenced by growing the worms in plates containing IPTG-induced *E. coli* HT115 expressing anti-gfp dsRNA (RNAi plate)^33^. For each replicate (at least 11 replicates per strain) 5 L4 worms were picked into a RNAi plate. From the progeny of these worms, one silenced adult was picked into a regular growth plate without IPTG and allowed to produce progeny (F1). For each subsequent generation (until F5) a single silenced adult was picked and propagated. In the case that no silenced worms were found in any given plate, a single randomly selected adult was picked and propagated. Then, the plate was washed with 1mL M9 buffer, 10μL of sodium azide was then added. The samples were spun down and 10-20μL of the worm pellet were placed at a microscope slide and observed under a Leica DM6B Fluorescence microscope to count the proportion of worms expressing GFP. Between 50 and 150 worms per biological replicate were counted.

### Statistical analysis

Statistical tests were performed using either the stats module from SciPy 1.13.1^184^ or on an R framework using the ggpubr package^191^. The details of every statistical test performed are specified at the figure legends. **** represents p<0.0001, *** p<0.001, ** p<0.01, * p<0.05 and ns p≥0.05. In all the boxplots, the central line represents the median, box boundaries represent the lower and upper quartiles respectively, and whiskers represent maximum and minimum values. For the mortal germline phenotype, at least 10 lineages per mutant were evaluated. For the quadruple mutant phenotype at least 100 animals per generation and condition were scored. In the RNAi inheritance, at least 11 lineages per mutant were used. For ChIP-Seq at least 2 biological replicates were used, for RNA-Seq and sRNA-Seq at least 3 biological replicates were used and for WGS at least 4 biological replicates were used.

## Supplementary document S1

**Figure S1.**
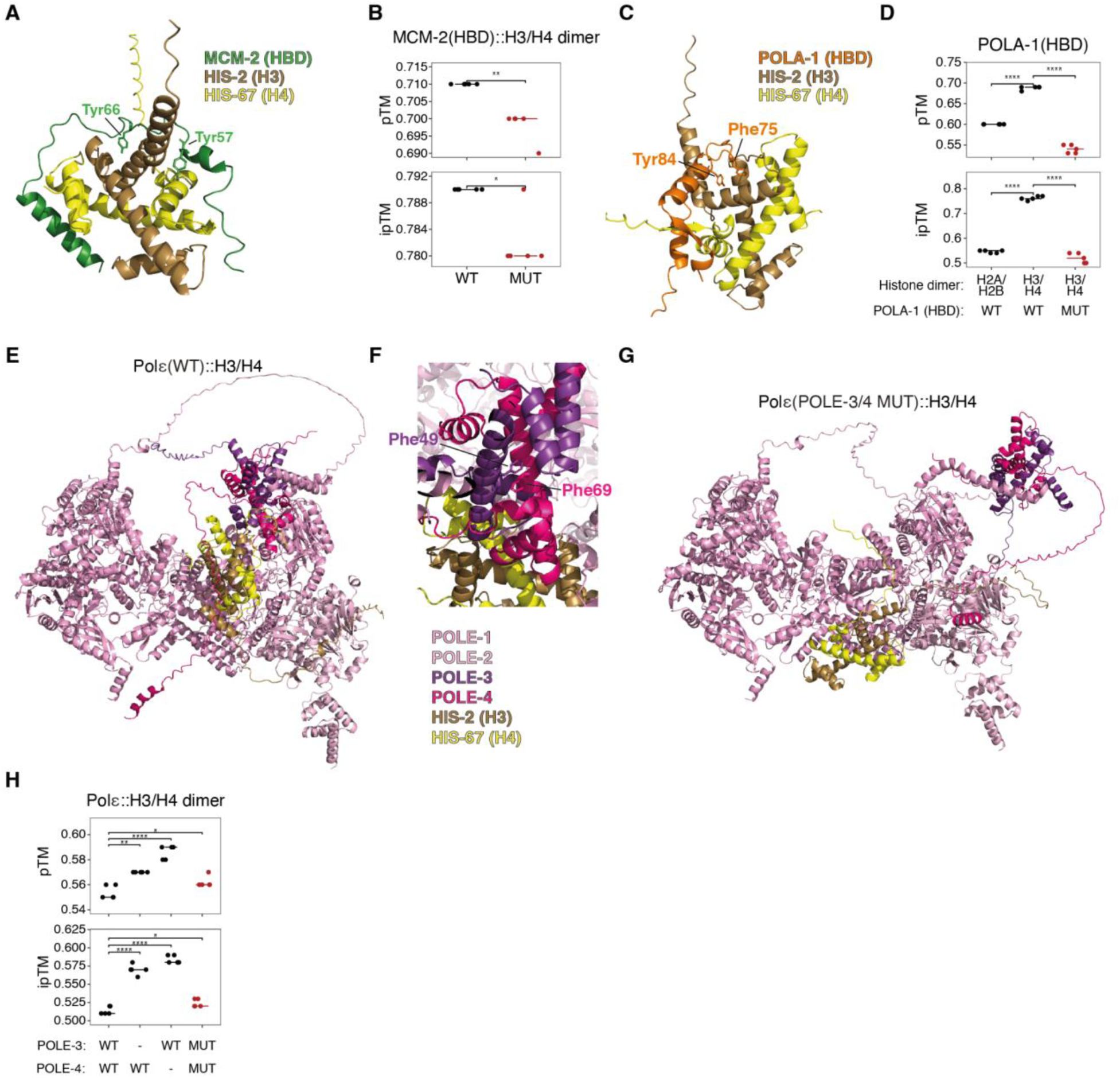
AlphaFold3 models of the replisome components and H3/H4 histones. **(A)** AlphaFold3 model for the MCM-2 HDB with an H3/H4 dimer. **(B)** Model-wide metrics for the wild-type (WT) and mutant MCM-2 histone-binding domains (HBDs) with an H3/H4 dimer. **(C)** Model for the POLA-1 HBD with an H3/H4 dimer. **(D)** Model-wide metrics for the WT and mutant POLA-1 HBDs with either H3/H4 or H2A/H2B dimers. **(E)** Model for the WT Polε holoenzyme with a H3/H4 dimer. **(F)** Close up of the interaction between POLE-3 and POLE-4, highlighting the crucial residues for their dimerization, which in turn, allow their interaction to H3/H4 dimers. **(G)** Model for the Polε holoenzyme with mutant POLE-3 and POLE-4, highlighting the predicted displacement of the POLE-3/POLE-4 and H3/H4 dimers. **(H)** Model-wide metrics for the WT, mutant, POLE-3 depleted or POLE-4 depleted Polε holoenzymes. All statistics calculated using a two-tailed t-student test. **** represents p<0.0001, ** p<0.01, * p<0.05, ns p≥0.05.

**Figure S2.**
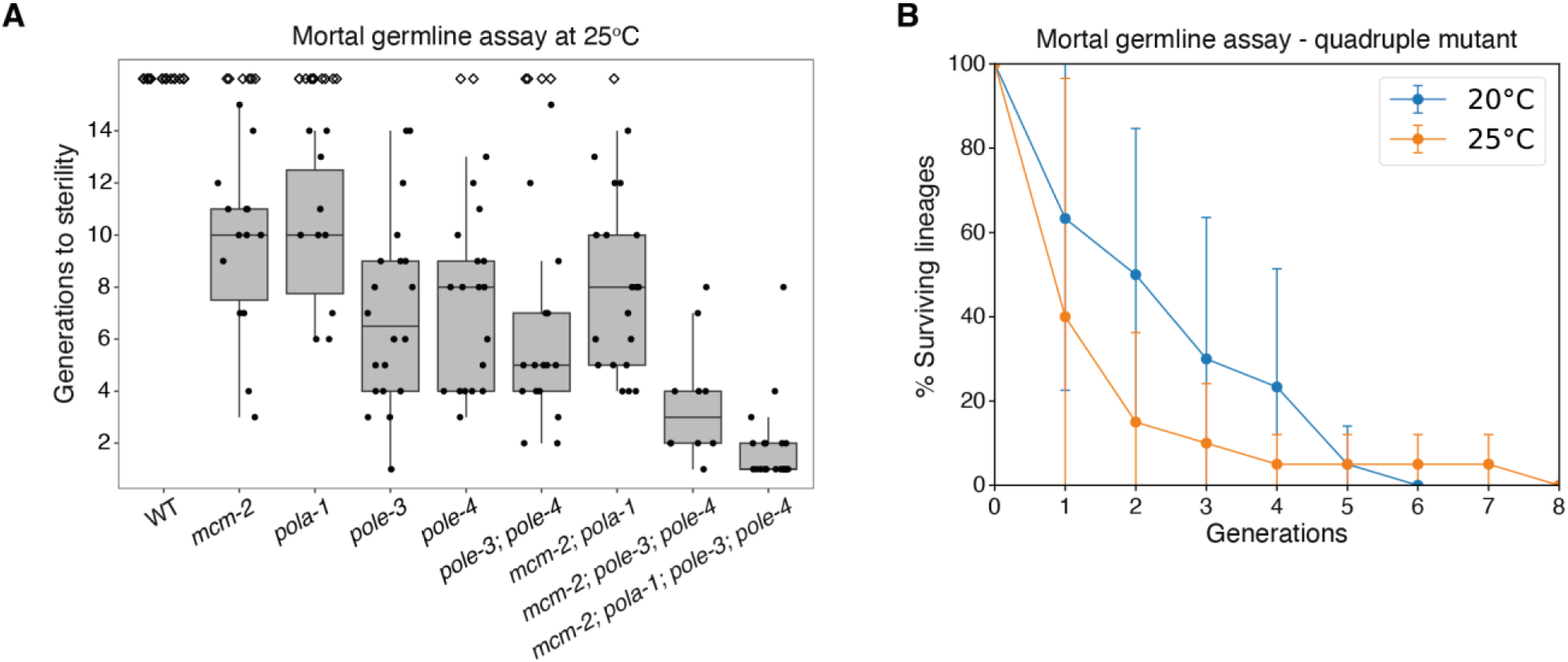
Mortal germline (Mrt) phenotype observed in the replisome mutants. **(A)** Mortal germline (Mrt) phenotype at 25℃ for all the replisome mutant strains. *n=20* lineages per strain, *mcm-2; pole-3; pole-4* has *n=9* lineages. **(B)** Mrt phenotype for the quadruple mutant at 20℃ and 25℃. Error bars represent standard deviation. *n=*2 independent experiments with 10 lineages each at 25℃ and *n=7* independent experiments with 5 lineages each at 20℃.

**Figure S3.**
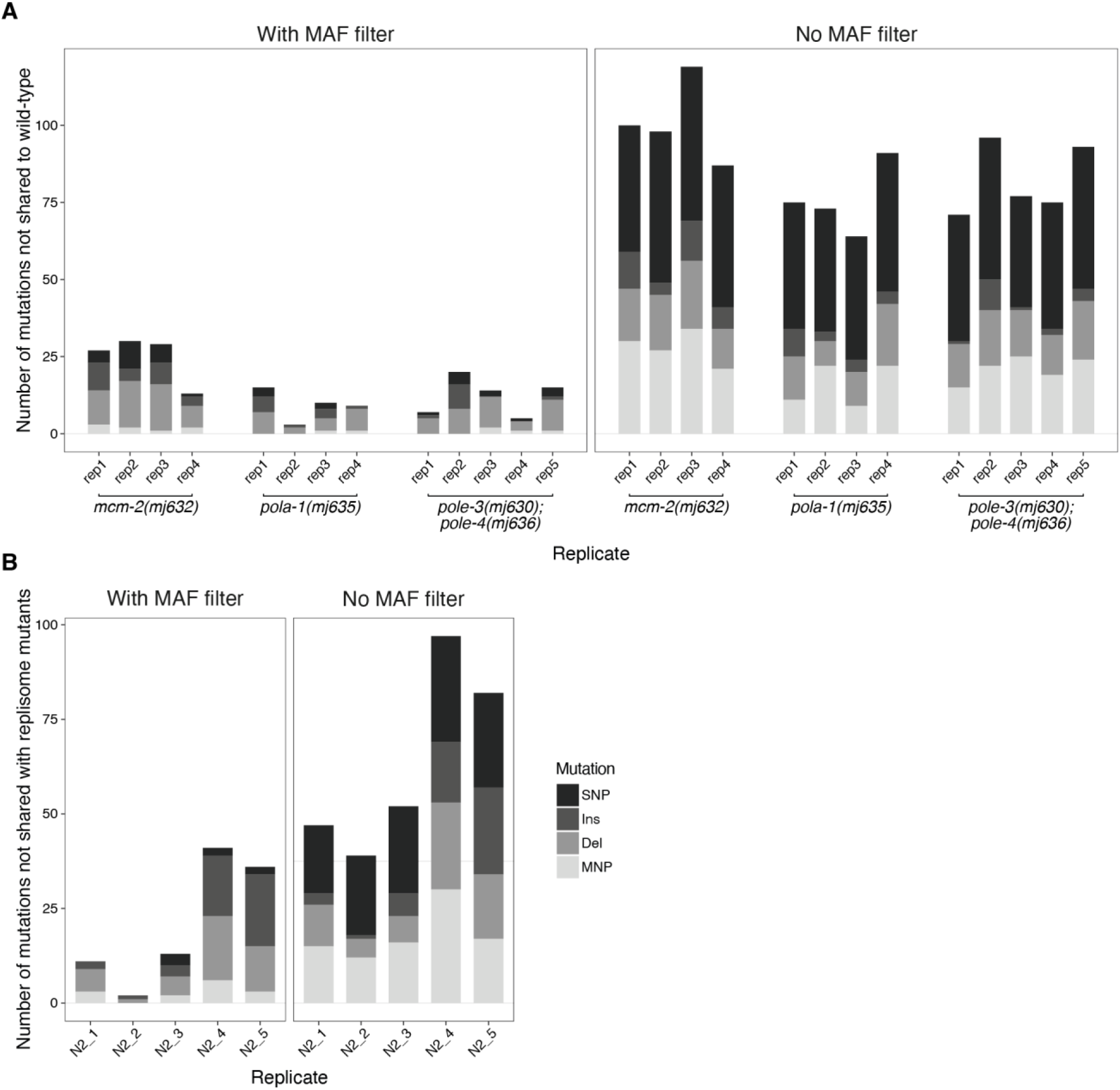
Variants called in each of the strains. **(A)** Number of mutations found in the replisome mutants not found in WT. Left panel: number of mutations found per replicate using a minor allele frequency (MAF) of 0.1. Right panel: number of mutations per replicate without filtering for MAF. **(B)** The number of mutations differing from the reference genome found in the WT strain, which are not found in any of the replisome mutants, is similar to the number of mutations differing from the reference genome found in the replisome mutants but not shared with WT. Left panel: number of mutations found per replicate using a minor allele frequency (MAF) of 0.1. Right panel: number of mutations per replicate without filtering for MAF.

**Figure S4.**
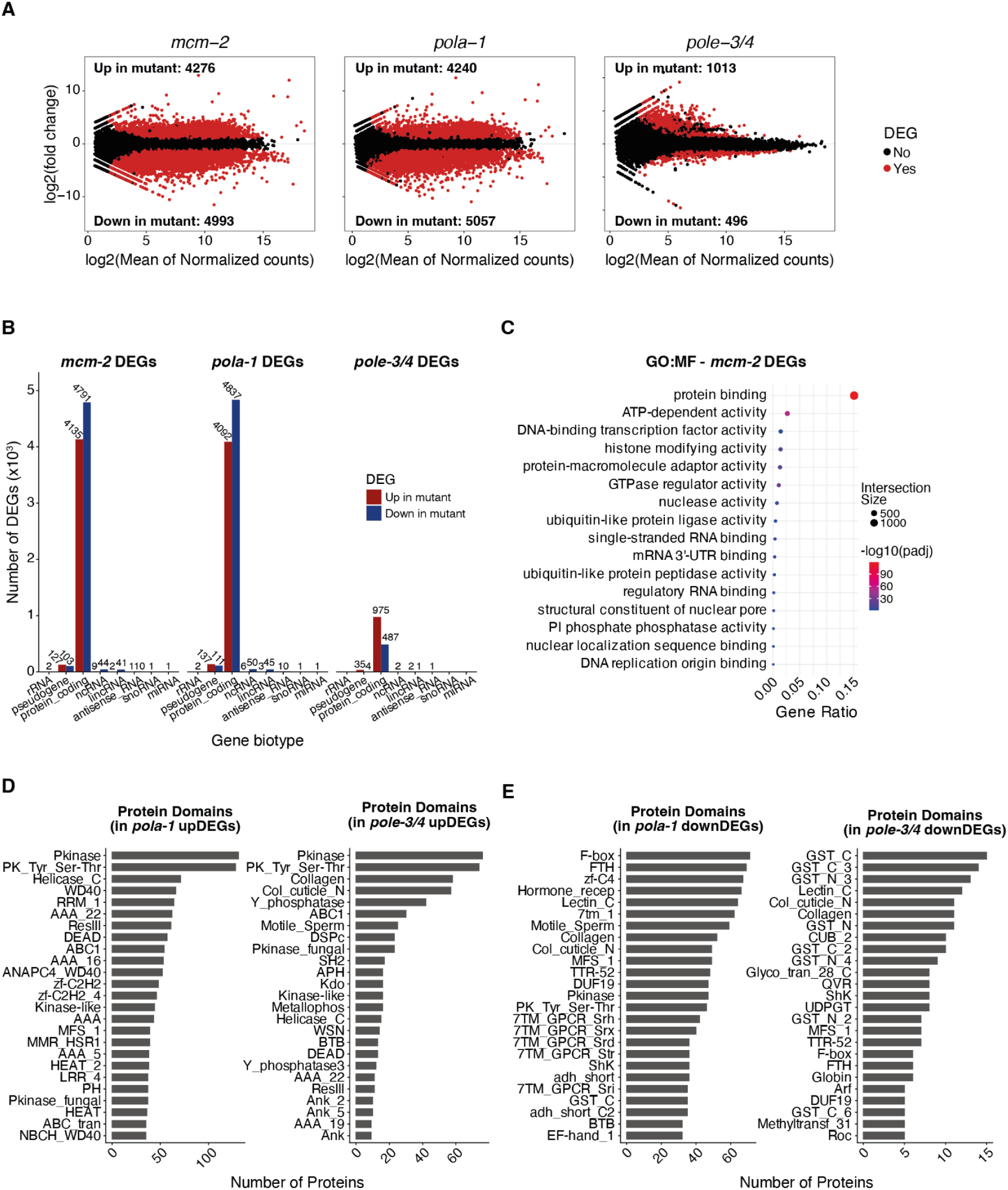
Gene deregulation in the replisome mutants. **(A)** MA plots of the mRNA-sequencing data showing differentially expressed genes (DEGs) in the *mcm-2(mj632)*, *pola-1(mj635)* and *pole-3(mj630); pole-4(mj636)* mutants. **(B)** Gene biotypes observed amongst DEGs. (C) Most common GO terms found in the *mcm-2(mj632)* DEGs. **(D-E)** Top 25 most common protein domains found in DEGs of *pola-1(mj635)* **(D)** or *pole-3(mj630); pole-4(mj636)* **(E)** mutants.

**Figure S5.**
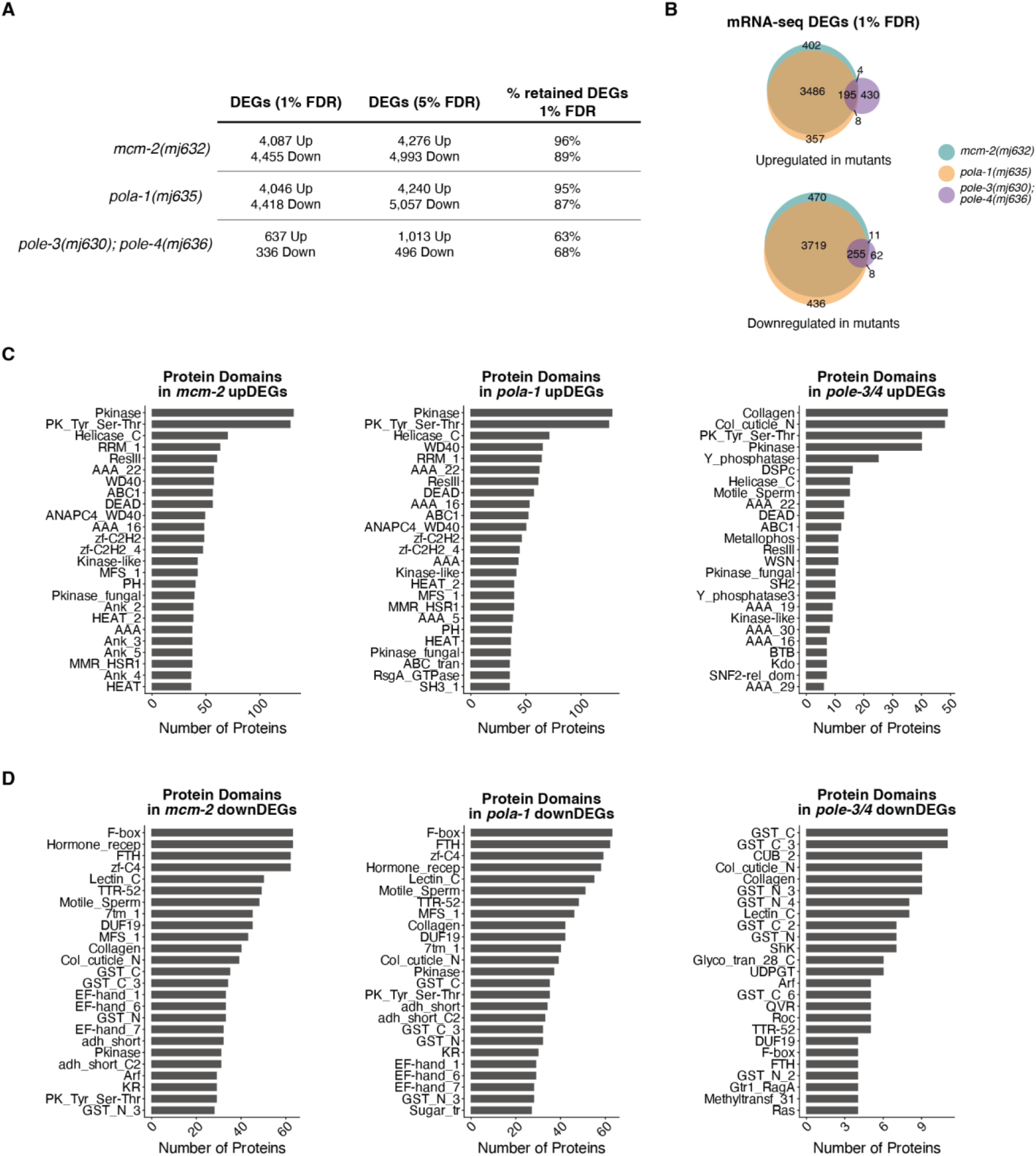
Gene deregulation in the replisome mutants using a threshold of 1% FDR. **(A)** Number of DEGs per mutant obtained when using 1% FDR and 1 log2 Fold Change thresholds and the proportion of DEGs using 0.5% FDR and 1 log2 Fold Change threshold maintained when using the more stringent threshold. **(B)** DEGs shared across the different mutants using the more stringent thresholds. **(C-D)** Top 25 most common protein domains found in up-**(C)** and downDEGs **(D)** in the replisome mutants using the more stringent threshold. DEGs, differentially expressed genes.

**Figure S6.**
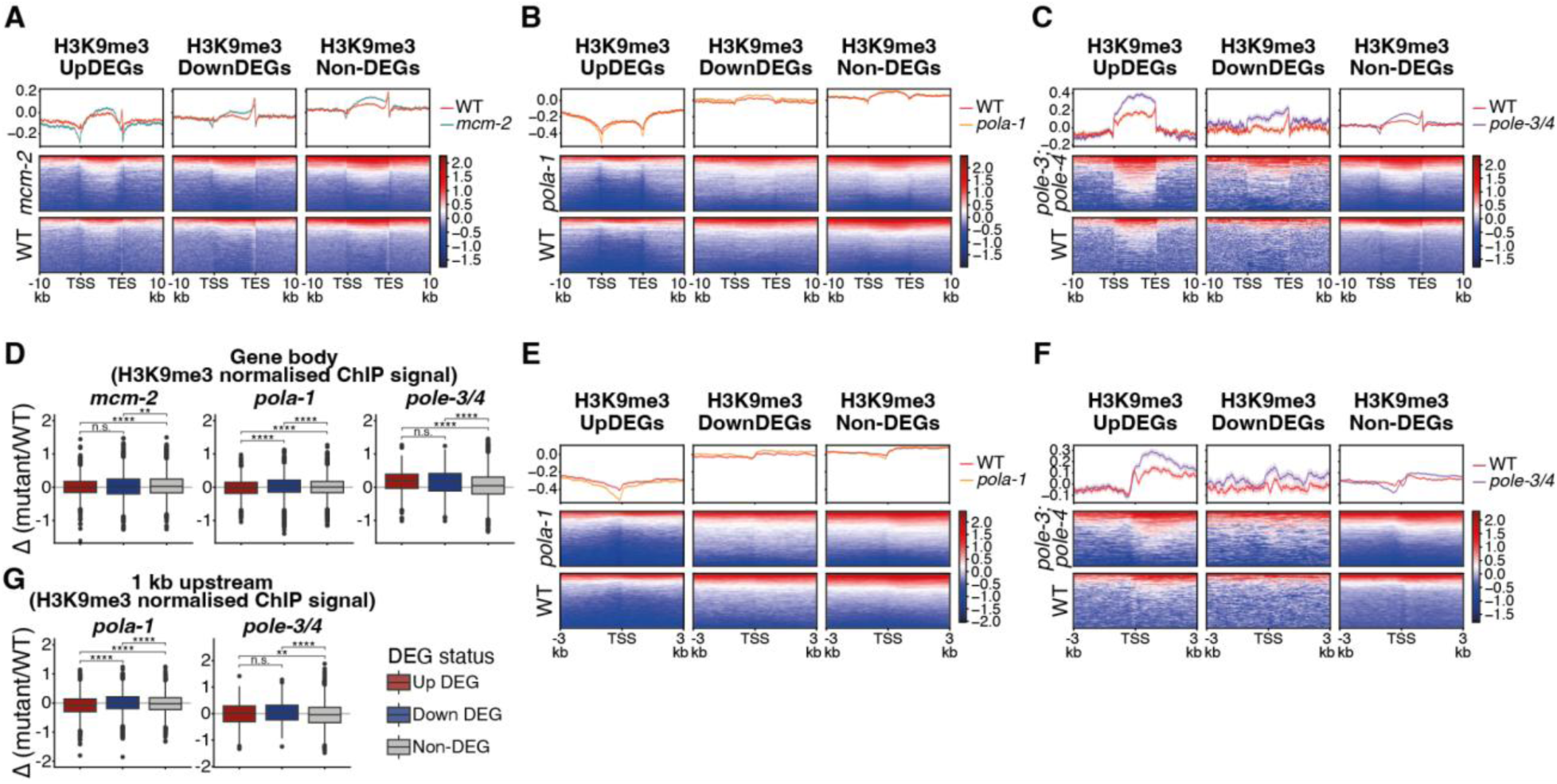
Changes in H3K9me3 across deregulated genes in the replisome mutants. **(A-C)** Metagene plots showing changes in H3K9me3 across the gene body of DEGs and non-DEGs of *mcm-2(mj632)* **(A)**, *pola-1(mj635)* **(B)**, and *pole-3(mj630); pole-4(mj636)* **(C)** mutants. ChIP-Seq signal is shown as the z-score of the log2 scaled BEADS-normalized signal. **(D)** Differences in magnitude of the difference in normalized H3K9me3 ChIP-Seq signal (represented as delta z-score) in the gene body of the gene sets in the different mutants. **(E-F)** Metagene plots for H3K9me3 signal in N2, *pola-1(mj635)* **(E)** and *pole-3(mj630); pole-4(mj636)* **(F)** ±3kb around the TSS of up- and downDEGs and non-DEGs. ChIP-Seq signal is shown as the z-score of the log2 scaled BEADS-normalized signal. **(G)** The magnitude of the difference in normalized H3K9me3 ChIP-Seq signal 1kb directly upstream of the TSS of the gene sets in *pola-1(mj635)* and *pole-3(mj630); pole-4(mj636)* mutants. P-values calculated using a two-sided Wilcoxon rank sum test with Bonferroni-Holm correction. **** represents p<0.0001, ** p<0.01, ns p≥0.05. DEG, differentially expressed gene; TES, transcription end site; TSS, transcriptional start site.

**Figure S7.**
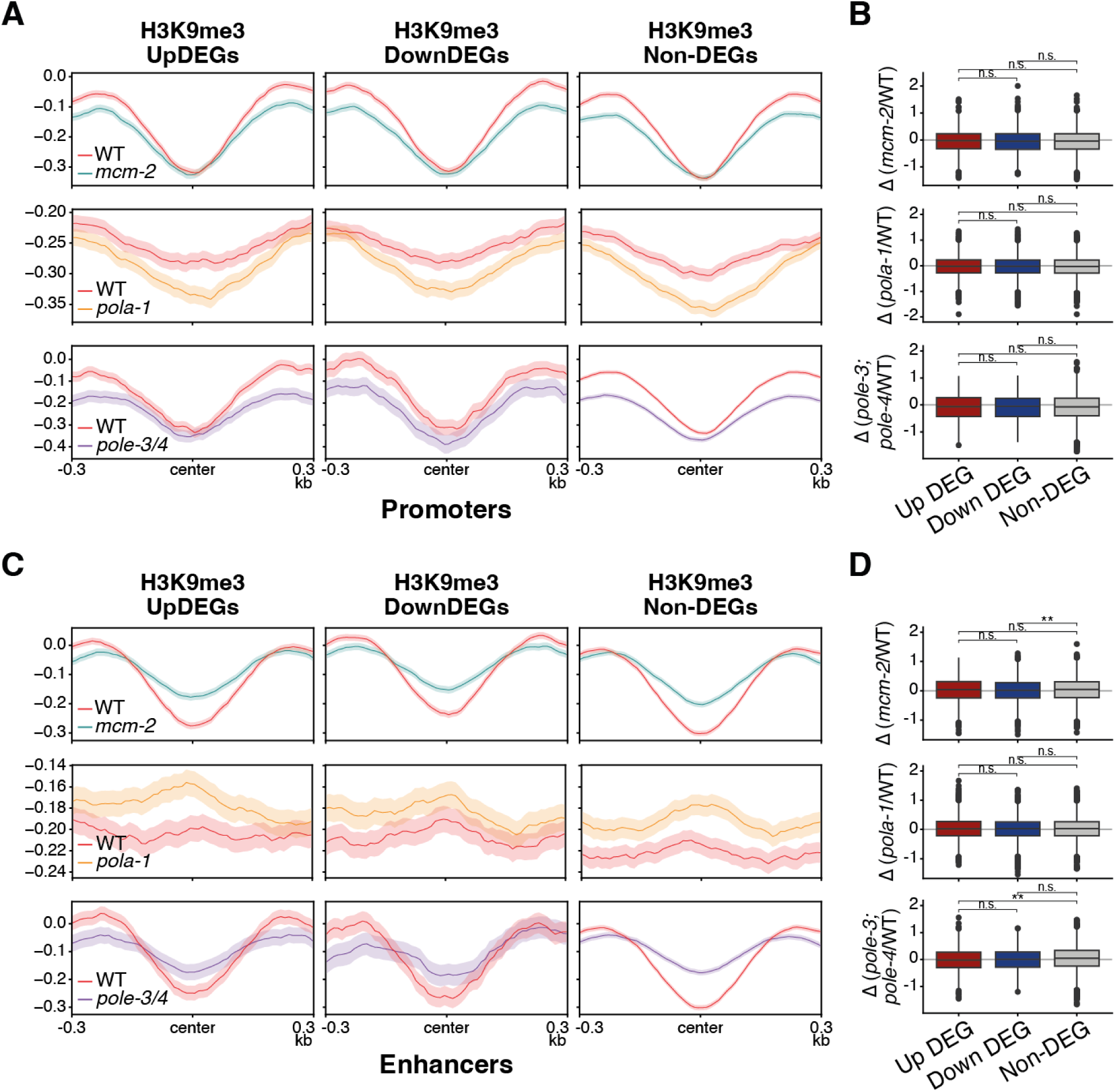
Changes in H3K9me3 in annotated promoters and enhancers of deregulated genes. **(A)** Metagene plots showing changes in H3K9me3 across annotated promoters of DEGs and non-DEGs in the different replisome mutants. **(B)** The magnitude of the difference in normalized H3K9me3 ChIP-Seq signal in annotated promoter sets across the mutants. **(C)** Metagene plots showing changes in H3K9me3 across annotated enhancers of DEGs and non-DEGs in the replisome mutant. **(D)** The magnitude of the difference in normalized H3K9me3 ChIP-Seq signal in annotated enhancer sets across the mutants. P-values calculated using a two-sided Wilcoxon rank sum test with Bonferroni-Holm correction. ** represents p<0.01, ns p≥0.05. DEGs, differentially expressed genes.

**Figure S8.**
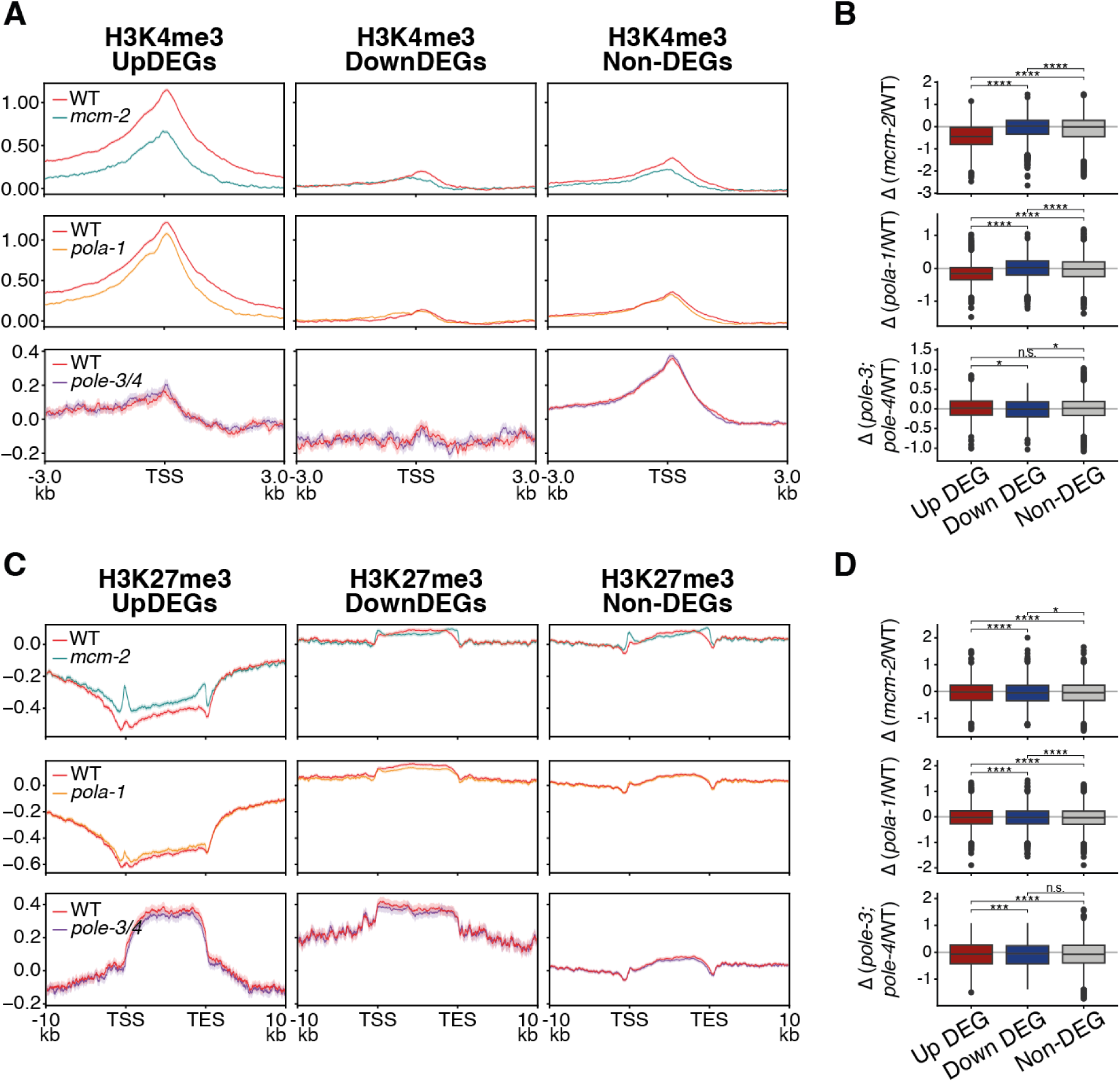
Changes in H3K27me3 and H3K4me3 in deregulated genes. **(A)** Metagene plots showing changes in H3K4me3 ±3kb of the TSS of the replisome mutants’ deregulated genes. **(B)** The magnitude of the difference in normalized H3K4me3 ChIP-Seq signal ±500bp of the TSS of the gene sets across the mutants. **(C)** Metagene plots showing changes in H3K27me3 across the gene body of the replisome mutants’ DEGs and non-DEGs. **(D)** The magnitude of the difference in normalized H3K27me3 ChIP-Seq signal in the gene body of the gene sets across the mutants. P-values calculated using a two-sided Wilcoxon rank sum test with Bonferroni-Holm correction. **** represents p<0.0001, *** p<0.001, * p<0.05, ns p≥0.05. DEGs, differentially expressed genes.

**Figure S9.**
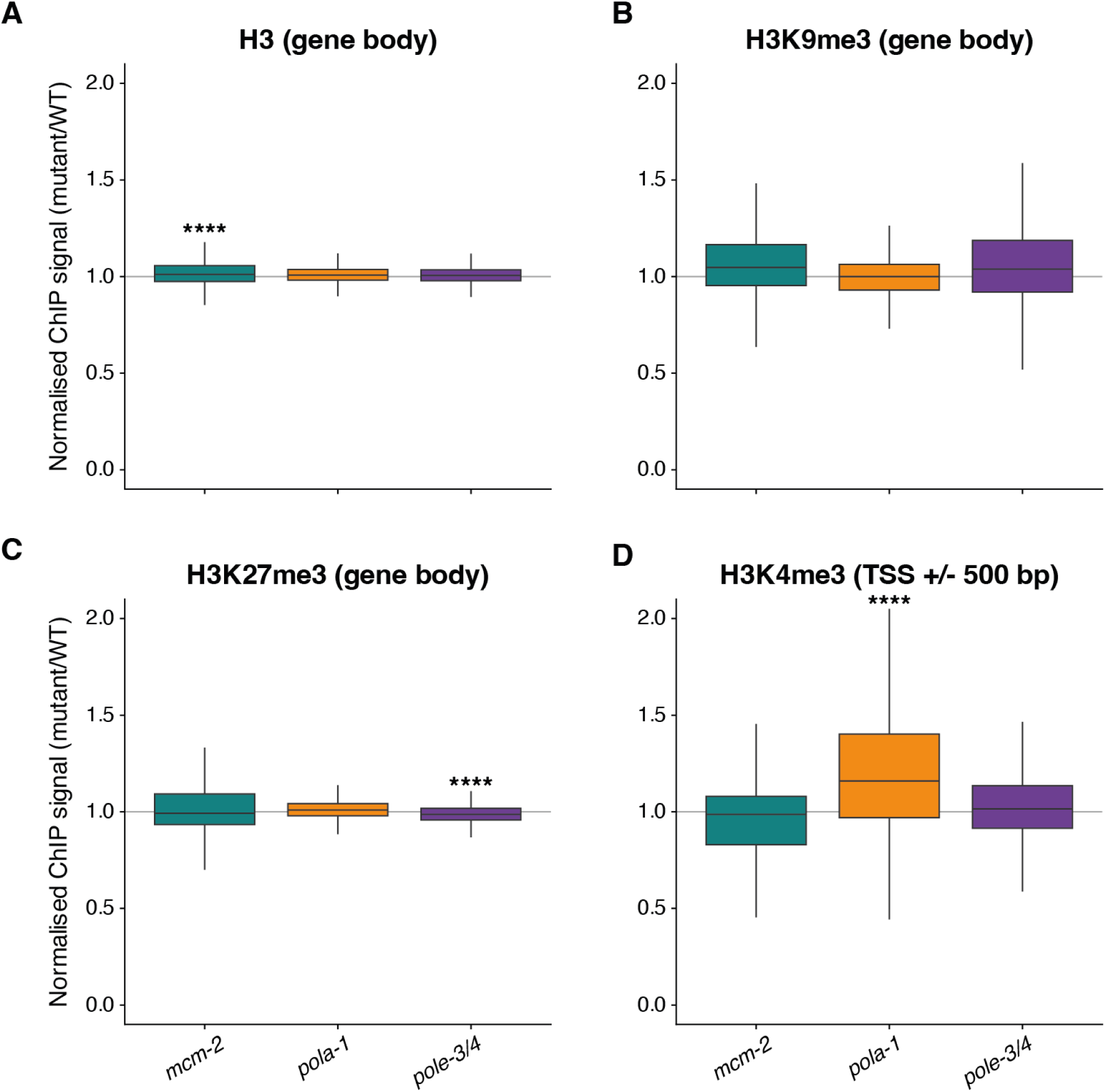
Changes in chromatin across protein-coding genes in the replisome mutants. **(A-C)** Changes in the distribution of H3 **(A)**, H3K9me3 **(B)** or H3K27me3 **(C)** through the gene bodies of all protein genes. **(D)** Changes in the distribution of H3K4me3 ±500bp of the TSS of all protein genes. Chromatin changes are expressed as the ratio of the normalized ChIP signal in the mutant over the normalized ChIP signal in wild type. P-values calculated by comparing the replisome mutant normalized ChIP signal to its respective wild type control, using a two-sided Wilcoxon rank sum test with Bonferroni-Holm correction. **** represents p<0.0001.

**Figure S10.**
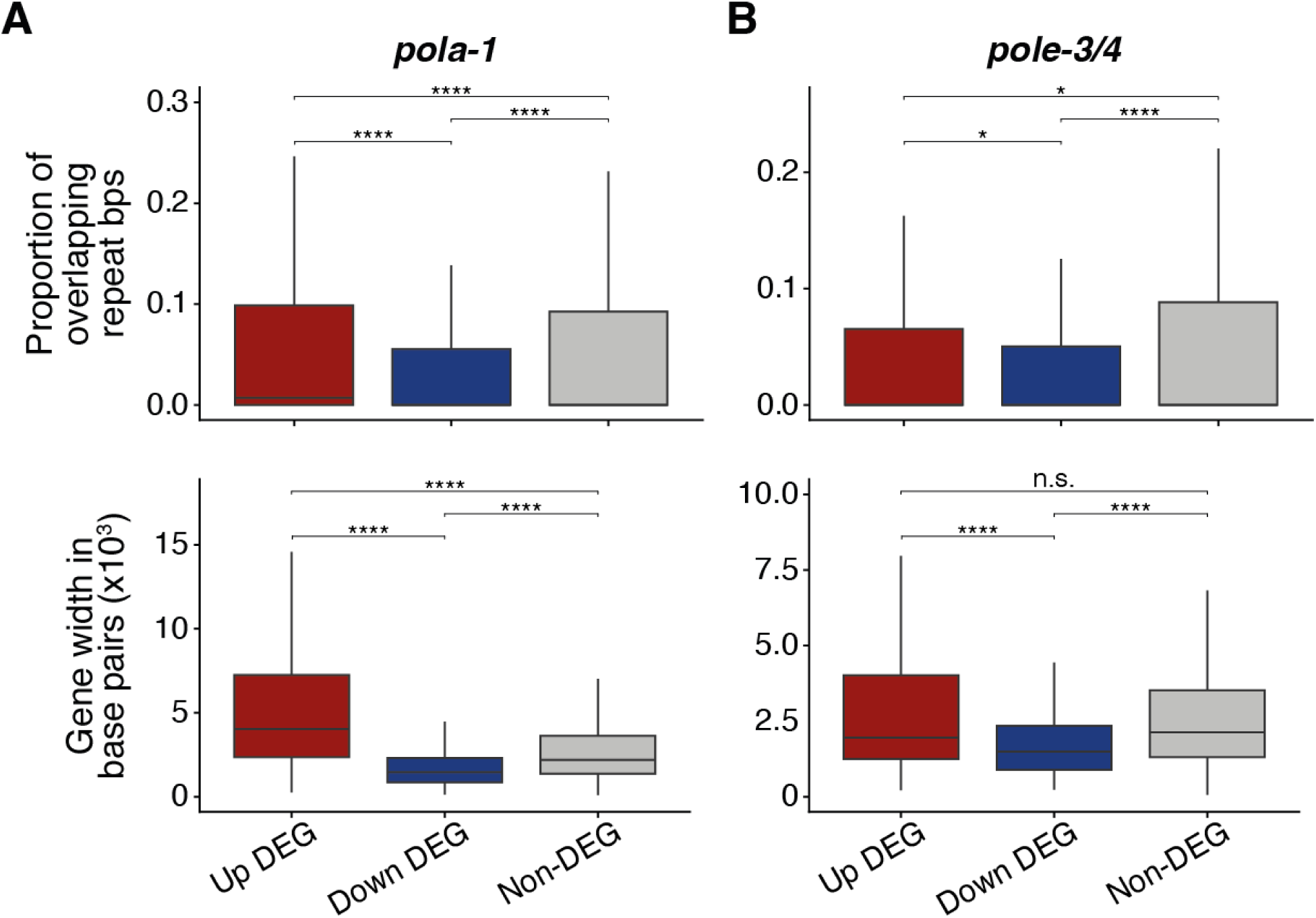
Repeat content and size of deregulated genes in replisome mutants. **(A)** Upper panel: Proportion of up/downregulated DEGs and non-DEGs covered in repeats in *pola-1(mj632)*. Lower panel: Gene body length of up/downregulated DEGs and non-DEGs in *pola-1(mj632)*. **(B)** Upper panel: Proportion of up/downregulated DEGs and non-DEGs covered in repeats in *pole-3(mj630); pole-4(mj636)*. Lower panel: Gene body length of up/downregulated DEGs and non-DEGs in *pole-3(mj630); pole-4(mj636)*. P-values calculated using a two-sided Wilcoxon rank sum test with Bonferroni-Holm correction. **** represents p<0.0001, * p<0.05, ns p≥0.05. DEGs, differentially expressed genes.

**Figure S11.**
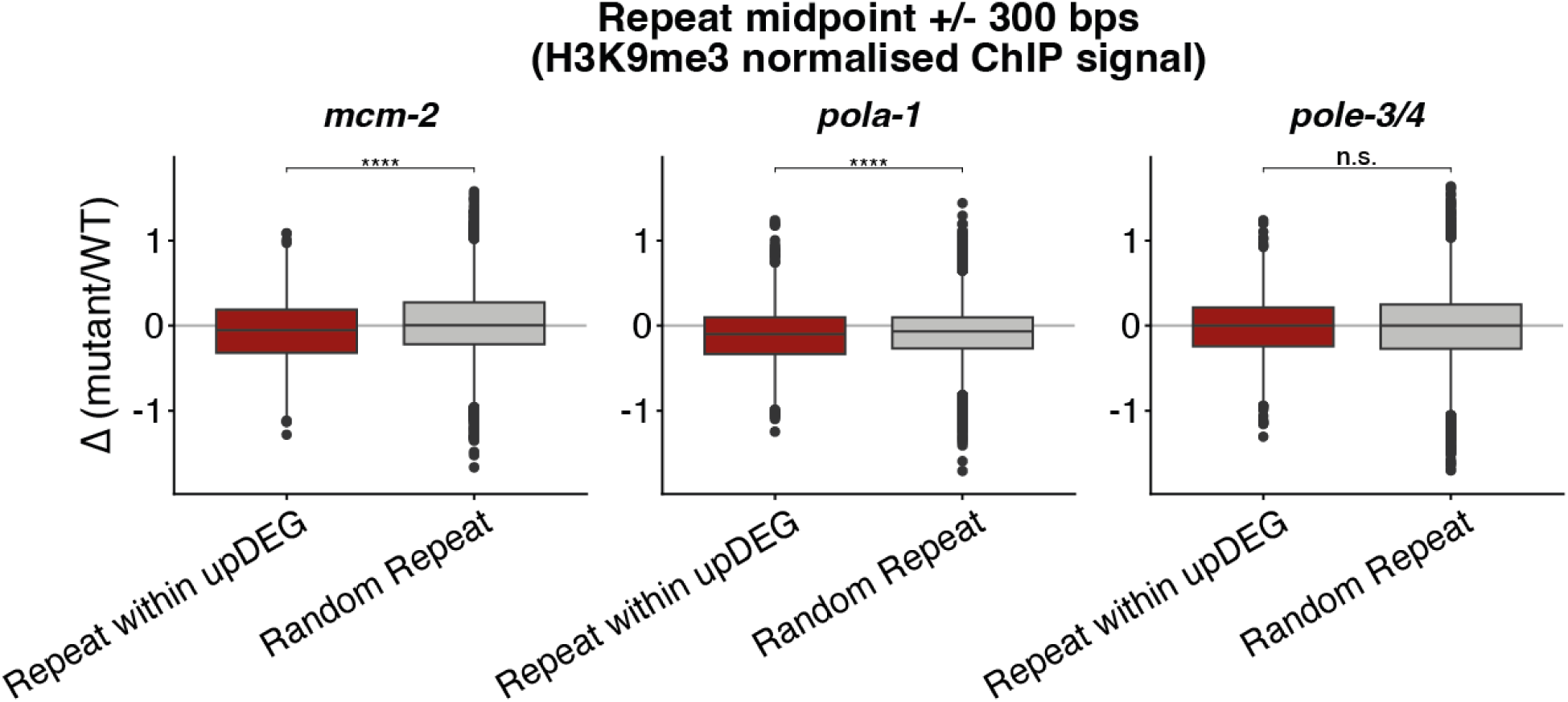
H3K9me3 at repeats overlapping with genes upregulated in replisome mutants. Magnitude of the difference in relative H3K9me3 levels ±300bp from the center of the repeats associated with upregulated genes across the replisome mutants and an equivalent set of random repeats. P-values calculated using a two-sided Wilcoxon rank sum test with Bonferroni-Holm correction. **** represents p<0.0001, ns p≥0.05.

**Figure S12.**
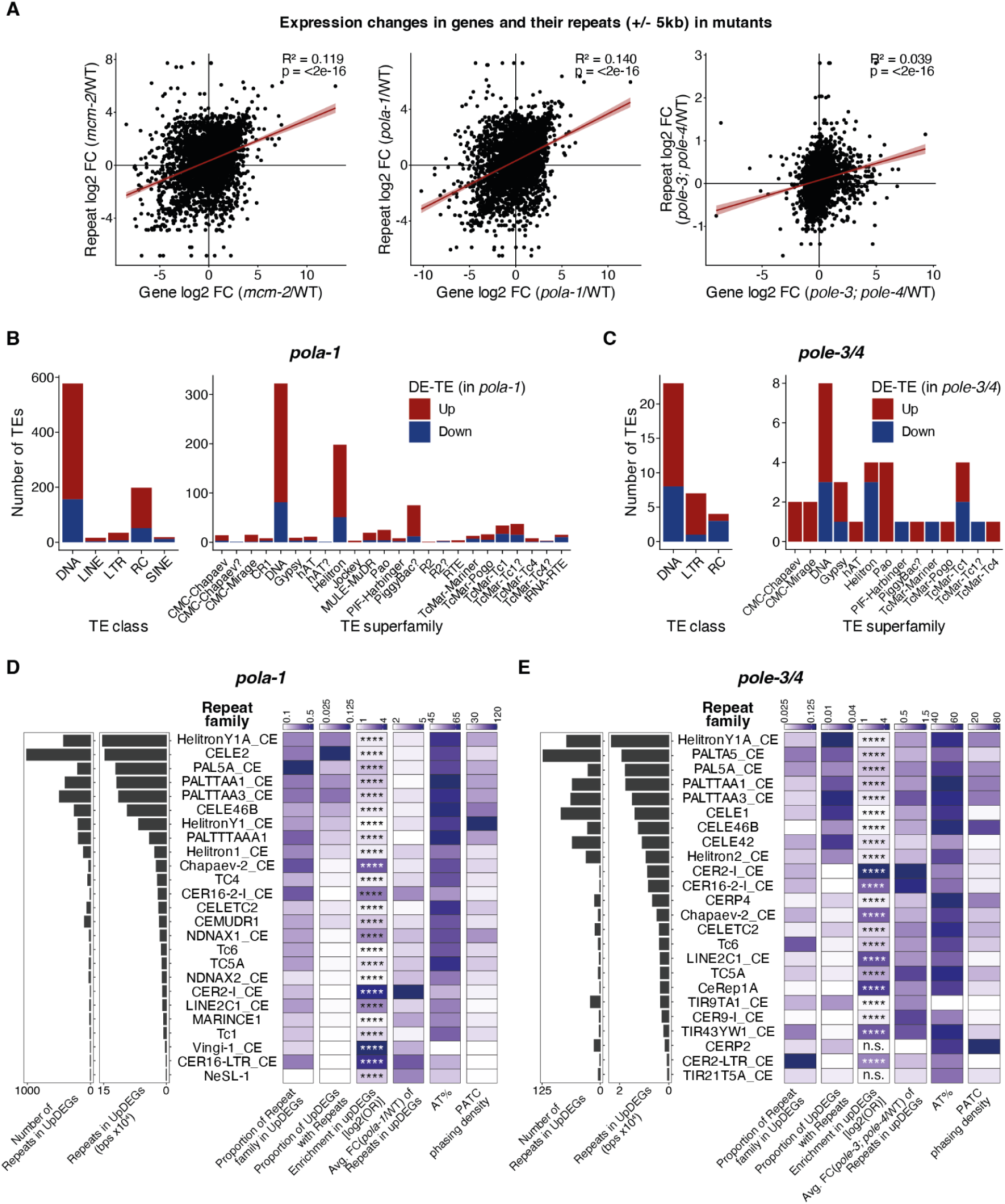
Co-regulation of genes and repeats in replisome mutants and the characterization of the repeat content. **(A)** Correlation between gene log2 fold change (FC) of genes and the log2 FC of the repeats overlapping the gene body ±5kb in the different replisome mutants. **(B-C)** Deregulated TEs in mRNA-sequencing by class and superfamily of *pola-1(mj632)* **(B)** or *pole-3(mj630); pole-4(mj636)* **(C)** mutants. **(D-E)** Top 25 repeat families with log2 odds ratio >0 and highest average log2 FC overlapping *pola-1(mj632)* upregulated DEGs **(D)** or top 24 overlapping *pole-3(mj630); pole-4(mj636)* upregulated DEGs **(E)**, sorted by bps of the repeat overlapping with upregulated genes. In **(D)** and **(E)**, columns show: number of repeat copies in upregulated genes per family, number of bases of repeat family in upregulated DEGs, proportion of the repeat family localized at upregulated DEGs, proportion of upregulated DEGs containing a copy of the repeat family, log2 odds ratio showing the enrichment and asterisks indicate the associated p-value significance of the enrichment (**** represents p<0.0001 and ns p≥0.05), average log2 FC of the members of the repeat family overlapping upregulated DEGs, AT percentage of the consensus sequence for the repeat family, and PATC phasing density for the consensus sequence of the repeat family. DEGs, differentially expressed genes.

**Figure S13.**
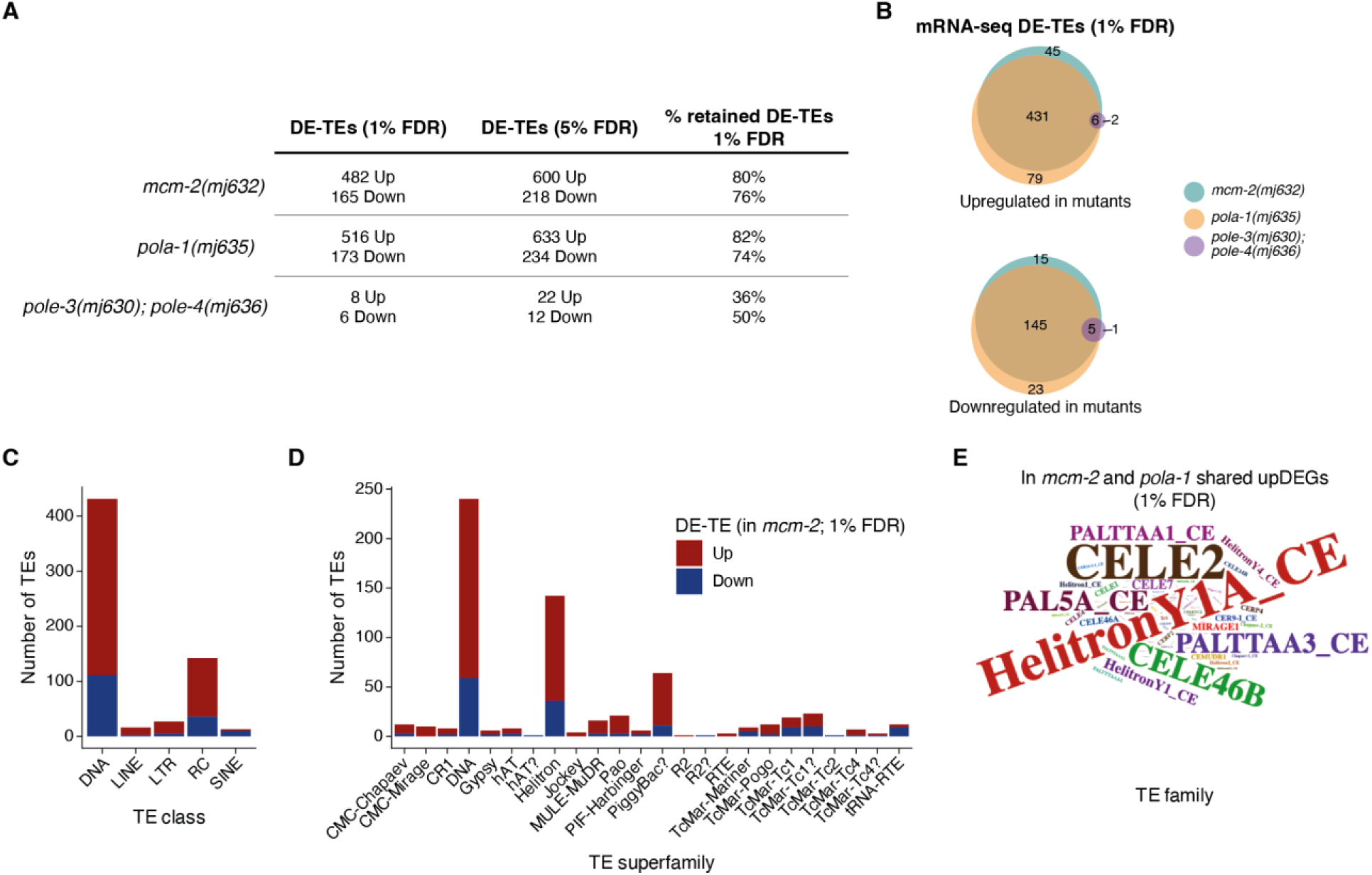
Repeat deregulation in the replisome mutants using a threshold of 1% FDR. **(A)** Number of DE-repeat per mutant obtained when using 1% FDR threshold and the proportion of DEGs using 0.5% FDR threshold maintained when using the more stringent threshold. **(B)** DE-repeats shared across the different mutants using the more stringent thresholds. **(C-D)** Class **(C)** and superfamily **(D)** of the DE-repeats in *mcm-2(mj632)* using the more stringent threshold. **(E)** Wordcloud showing the most common families of upregulated TEs shared between *mcm-2(mj632)* and *pola-1(mj635)* using the 1% FDR threshold.

**Figure S14.**
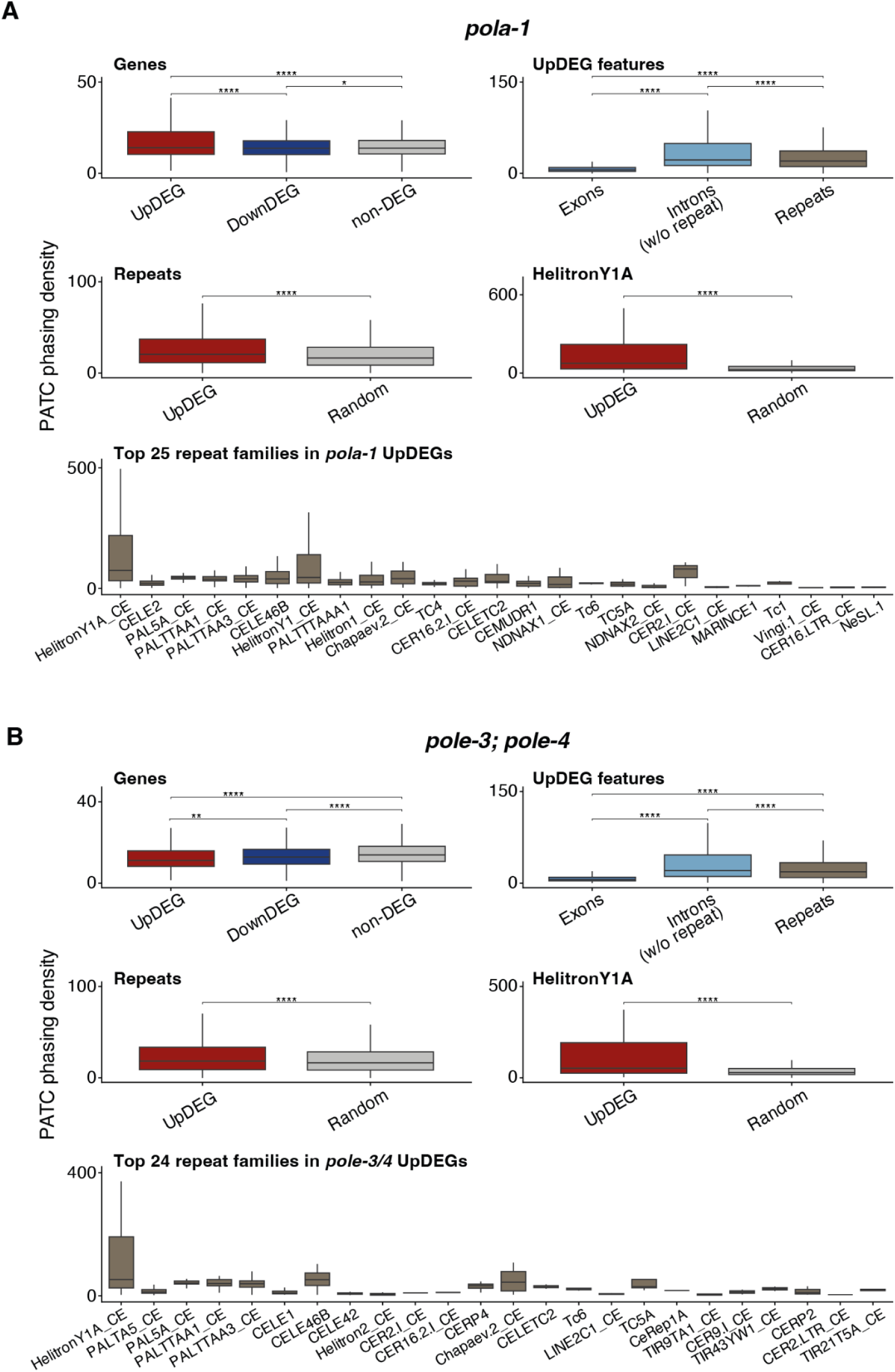
PATC phasing densities of genomic elements at upDEGs. **(A-B)** PATC phasing densities of genomic elements in upDEGs of *pola-1(mj632)* **(A)** or *pole-3(mj630); pole-4(mj636)* **(B)**. Upper left panel: Comparison of the PATC phasing density between up- and down-DEGs and non-DEGs. Upper right panel: PATC phasing density at exons, introns excluding repeats and repeats located at introns of upDEGs. Middle left panel: PATC phasing density of all repeats located within upregulated genes and a random set of repeats. Middle right panel: PATC phasing density of HelitronY1A located within upregulated genes and a random set of HelitronY1A. Bottom panel: PATC phasing density by family of the top 25 enriched families located at upDEGs of *pola-1(mj632)* or top 24 enriched families at upDEGs of *pole-3(mj630)); pole4(mj636).* Boxplots shown without outliers. P-values calculated using a two-sided Wilcoxon rank sum test with Bonferroni-Holm correction. **** represents p<0.0001, ** represents p<0.01 and * p<0.05. DEGs, differentially expressed genes.

**Figure S15.**
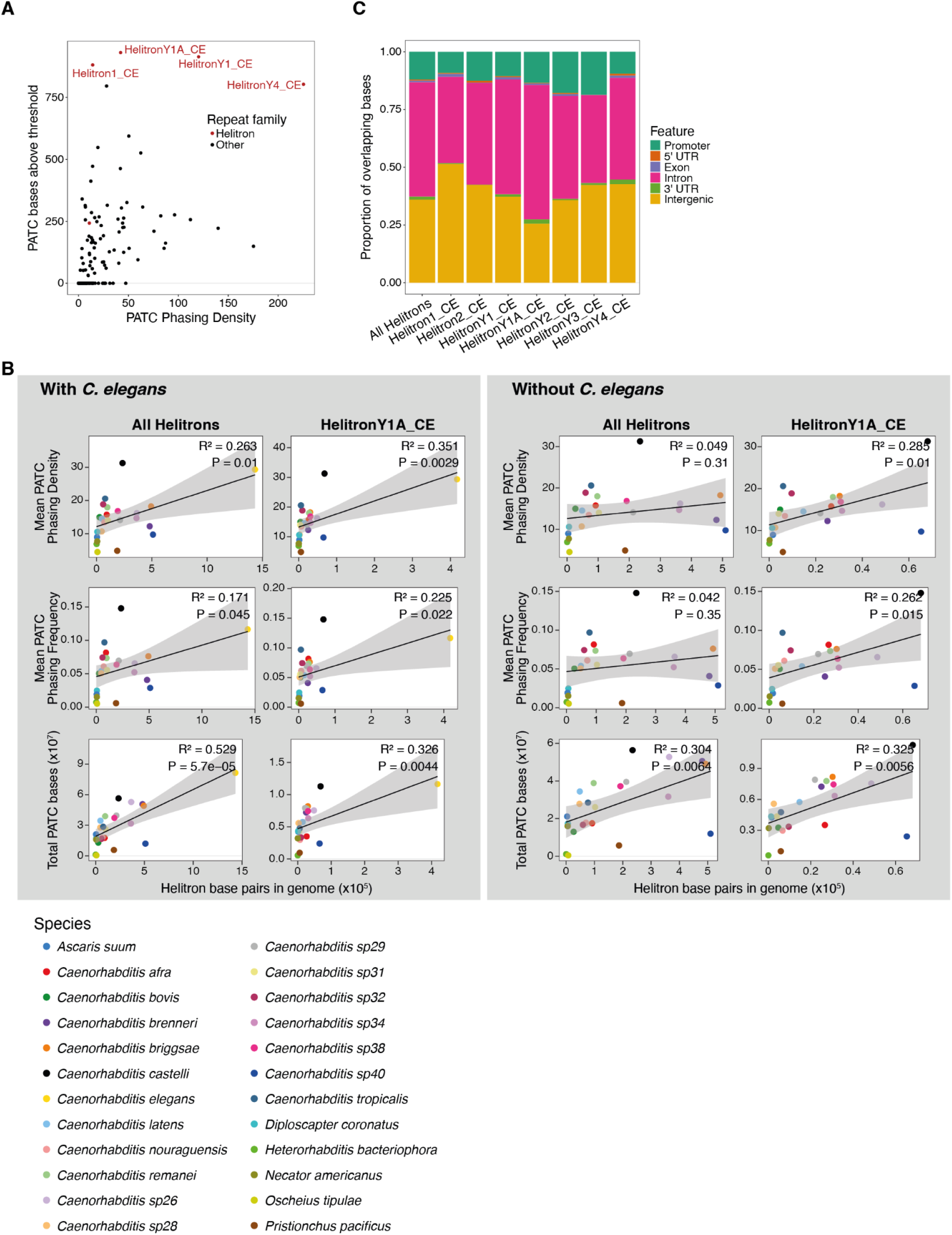
Nematode Helitrons include PATC-rich sequences. **(A)** PATC sequence signatures in the *C. elegans* repeat family consensus sequences. In the yy axis is shown the number of bases called as PATCs (above a threshold of 60), while the xx axis shows PATC phasing density. The Helitron families are highlighted. **(B)** Correlation between the abundance of all Helitron families, and the HelitronY1A family alone, and different PATC metrics across nematode genomes, suggesting that the genome-wide presence of PATCs is associated with Helitron abundance. Helitron annotation in these genomes was conducted using the DFAM *C. elegans* repeat library. Nevertheless, the positive correlation observed with the HelitronY1A family is observed also when the *C. elegans* genome is excluded (right panel). **(C)** Genomic features overlapping with the *C. elegans* Helitron families.

**Figure S16.**
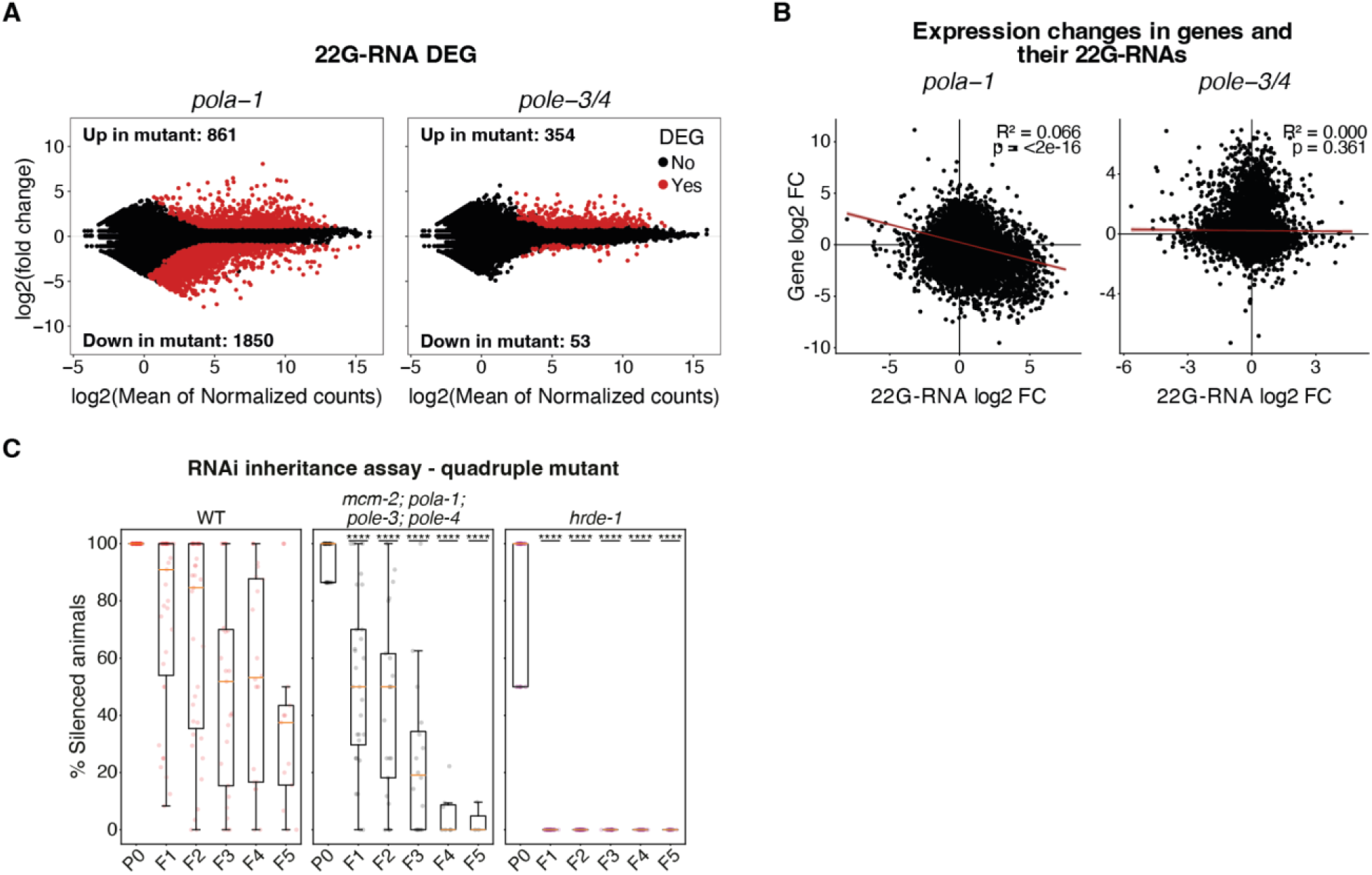
sRNA pathway deregulation in the replisome mutants. **(A)** MA plot for 22G-RNAs mapping to protein-coding genes in *pola-1(mj635)* and *pole-3(mj630); pole-4(mj636)* mutants compared to wild-type. *n=*4 biological replicates for N2 and *mcm-2(mj632)* and *n=*3 for *pola-1(mj635)* and *pole-3(mj630); pole-4(mj636)*. Genes with differential expression of mapped 22G-RNAs are shown in red, while genes without differentially expressed 22G-RNAs are shown in black. **(B)** Correlation between the log2 fold change (FC) of 22G-RNAs and the mRNA log2 FC of the gene they target in the *pola-1(mj635)* and *pole-3(mj630); pole-4(mj636)* mutants. **(C)** Proportion of worms per lineage per generation per strain maintaining the RNAi-induced *gfp* silencing. *n=*35 lineages per strain. P-values calculated with a two-tailed Fischer’s exact test. **** represents p<0.0001.

**Figure S17.**
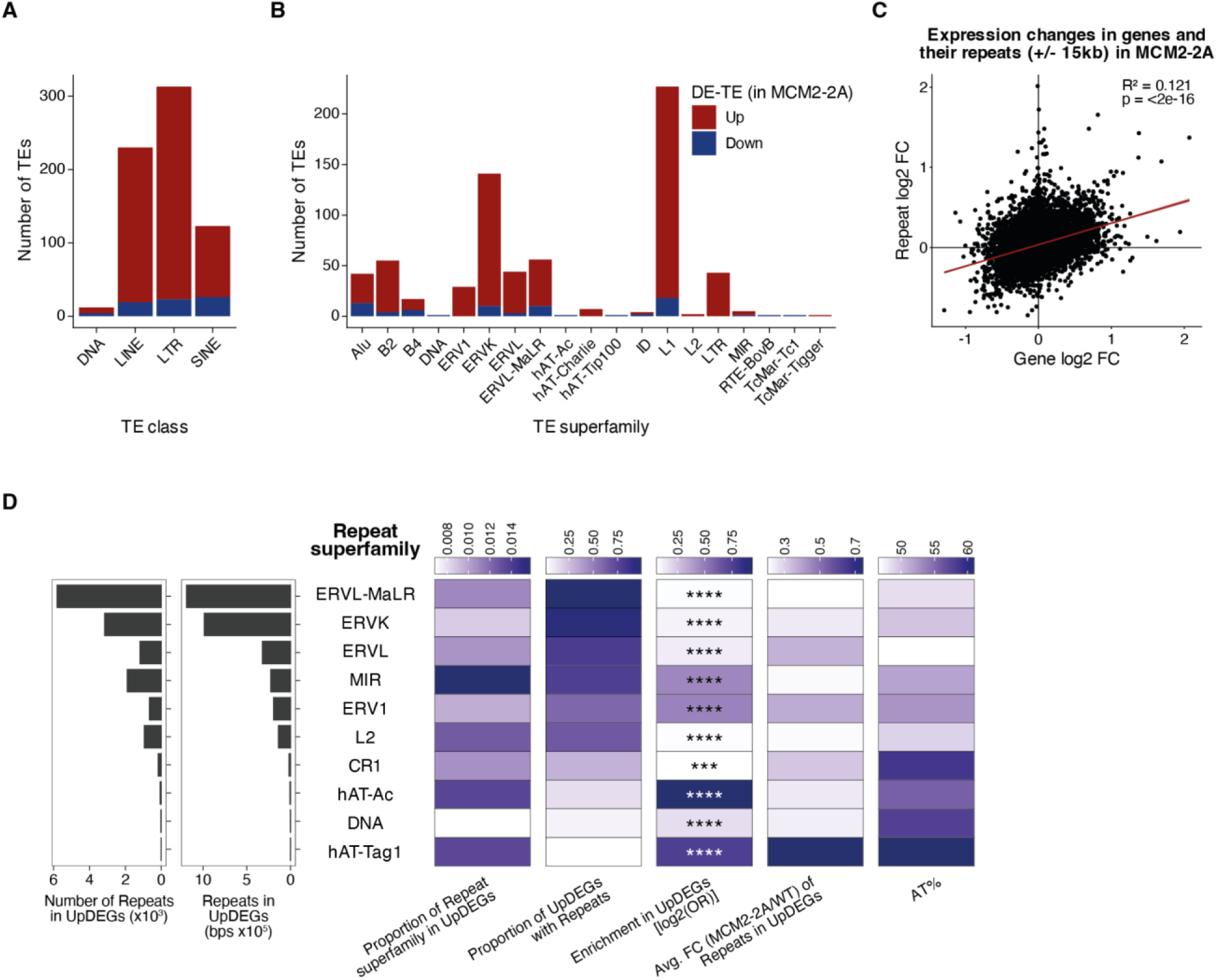
TE deregulation in MCM2-2A mESCs. **(A-B)** Deregulated TEs in mRNA-sequencing of MCM2-2A mutants, by class **(A)** and superfamily **(B)**. **(C)** Correlation between gene log2 fold change (FC) of genes and the log2 FC of the repeats located either at the gene body or within ±15kb. **(D)** Top 10 repeat superfamilies with log2 odds ratio >0 and highest average log2 fold change overlapping upregulated genes and the adjacent +/-15kb in MCM2-2A mESCs, sorted by bps of the repeat overlapping with upregulated genes. Columns show: number of repeat copies in upregulated genes per superfamily, number of bases of repeat superfamily in upregulated genes, proportion of the repeat superfamily localized at upregulated genes, proportion of upregulated genes containing a copy of the repeat superfamily, log2 odds ratio enrichment and significance, average log2 fold change of the members of the repeat superfamily overlapping upregulated genes, AT percentage of the consensus sequence for the repeat superfamily. **** represents p<0.0001 and *** p<0.001.

**Table S1.** AlphaFold chain pair metrics for the WT and mutant version of the MCM-2 HBD.

|  | **Replicate** | **H3** |  | **H4** |  |
|  |  | **PAE** | **iPTM** | **PAE** | **iPTM** |
|---|---|---|---|---|---|
| **Wt** | **1** | 0.99 | 0.84 | 0.99 | 0.81 |
|  | **2** | 1 | 0.84 | 0.98 | 0.81 |
|  | **3** | 1 | 0.84 | 1 | 0.81 |
|  | **4** | 1 | 0.84 | 0.99 | 0.81 |
|  | **5** | 1 | 0.83 | 0.99 | 0.81 |
| **Mut** | **1** | 1.32 | 0.82 | 1.01 | 0.8 |
|  | **2** | 1.35 | 0.81 | 1.03 | 0.79 |
|  | **3** | 1.33 | 0.81 | 1.01 | 0.79 |
|  | **4** | 1.34 | 0.81 | 1.03 | 0.79 |
|  | **5** | 1.42 | 0.8 | 1.05 | 0.78 |

**Table S2.** AlphaFold chain pair metrics for the WT and mutant version of the POLA-1 HBD.

|  | **Replicate** | **H3** |  | **H4** |  | **H2A** |  | **H2B** |  |
|  |  | **PAE** | **iPTM** | **PAE** | **iPTM** | **PAE** | **iPTM** | **PAE** | **iPTM** |
|---|---|---|---|---|---|---|---|---|---|
| **Wt** | **1** | 1.03 | 0.69 | 1.35 | 0.65 | 12.19 | 0.14 | 12.67 | 0.14 |
|  | **2** | 1.13 | 0.66 | 1.58 | 0.61 | 12.44 | 0.14 | 11.89 | 0.16 |
|  | **3** | 1.04 | 0.68 | 1.35 | 0.64 | 12.99 | 0.13 | 12.71 | 0.15 |
|  | **4** | 1.06 | 0.66 | 1.46 | 0.62 | 12.78 | 0.14 | 13.45 | 0.14 |
|  | **5** | 1.05 | 0.68 | 1.43 | 0.64 | 12.83 | 0.14 | 13 | 0.14 |
| **Mut** | **1** | 10.21 | 0.22 | 4.82 | 0.29 |  |  |  |  |
|  | **2** | 10.8 | 0.2 | 5.37 | 0.29 |  |  |  |  |
|  | **3** | 13.87 | 0.13 | 7.28 | 0.22 |  |  |  |  |
|  | **4** | 12.68 | 0.18 | 8.27 | 0.24 |  |  |  |  |
|  | **5** | 12.06 | 0.14 | 5.81 | 0.25 |  |  |  |  |

**Table S3.** AlphaFold chain pair metrics for the POLE-3/POLE-4 dimerization.

| **POLE-3** | **Replicate** | **POLE-4** |  |  |  |
|  |  | **WT** |  | **Mut** |  |
|  |  | **PAE** | **iPTM** | **PAE** | **iPTM** |
|---|---|---|---|---|---|
| **Wt** | **1** | 3.15 | 0.59 |  |  |
|  | **2** | 3.39 | 0.59 |  |  |
|  | **3** | 3.13 | 0.59 |  |  |
|  | **4** | 3.07 | 0.59 |  |  |
|  | **5** | 3.15 | 0.59 |  |  |
| **Mut** | **1** |  |  | 3.26 | 0.59 |
|  | **2** |  |  | 3.74 | 0.57 |
|  | **3** |  |  | 3.77 | 0.57 |
|  | **4** |  |  | 3.56 | 0.58 |
|  | **5** |  |  | 3.44 | 0.57 |

**Table S4.** Surviving lineages per generation at 20℃.

| **Generation** | **WT** | ***mcm-2(mj632)*** | ***pola-1(mj635)*** | ***pole-3(mj630); pole-4(mj636)*** |
|---|---|---|---|---|
| **1** | 10 | 10 | 10 | 10 |
| **2** | 10 | 10 | 10 | 10 |
| **3** | 10 | 10 | 10 | 10 |
| **4** | 10 | 10 | 10 | 10 |
| **5** | 10 | 10 | 10 | 10 |
| **6** | 10 | 10 | 10 | 10 |
| **7** | 10 | 10 | 10 | 10 |
| **8** | 10 | 10 | 10 | 10 |
| **9** | 10 | 10 | 10 | 10 |
| **10** | 10 | 10 | 10 | 10 |
| **11** | 10 | 10 | 10 | 10 |
| **12** | 10 | 10 | 10 | 10 |
| **13** | 10 | 10 | 10 | 10 |
| **14** | 10 | 10 | 10 | 10 |
| **15** | 10 | 10 | 10 | 10 |
| **16** | 10 | 10 | 10 | 10 |
| **17** | 10 | 10 | 10 | 10 |
| **18** | 10 | 10 | 10 | 10 |
| **19** | 10 | 10 | 10 | 10 |
| **20** | 10 | 10 | 10 | 10 |

**Table S5.**
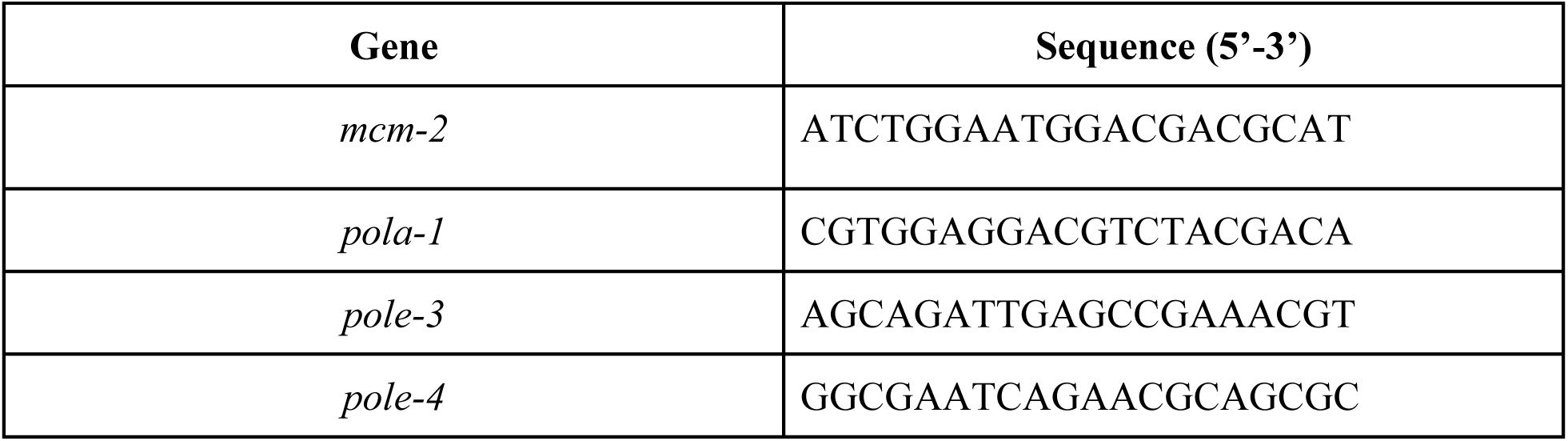
gRNA sequences used in this study.

**Table S6.**
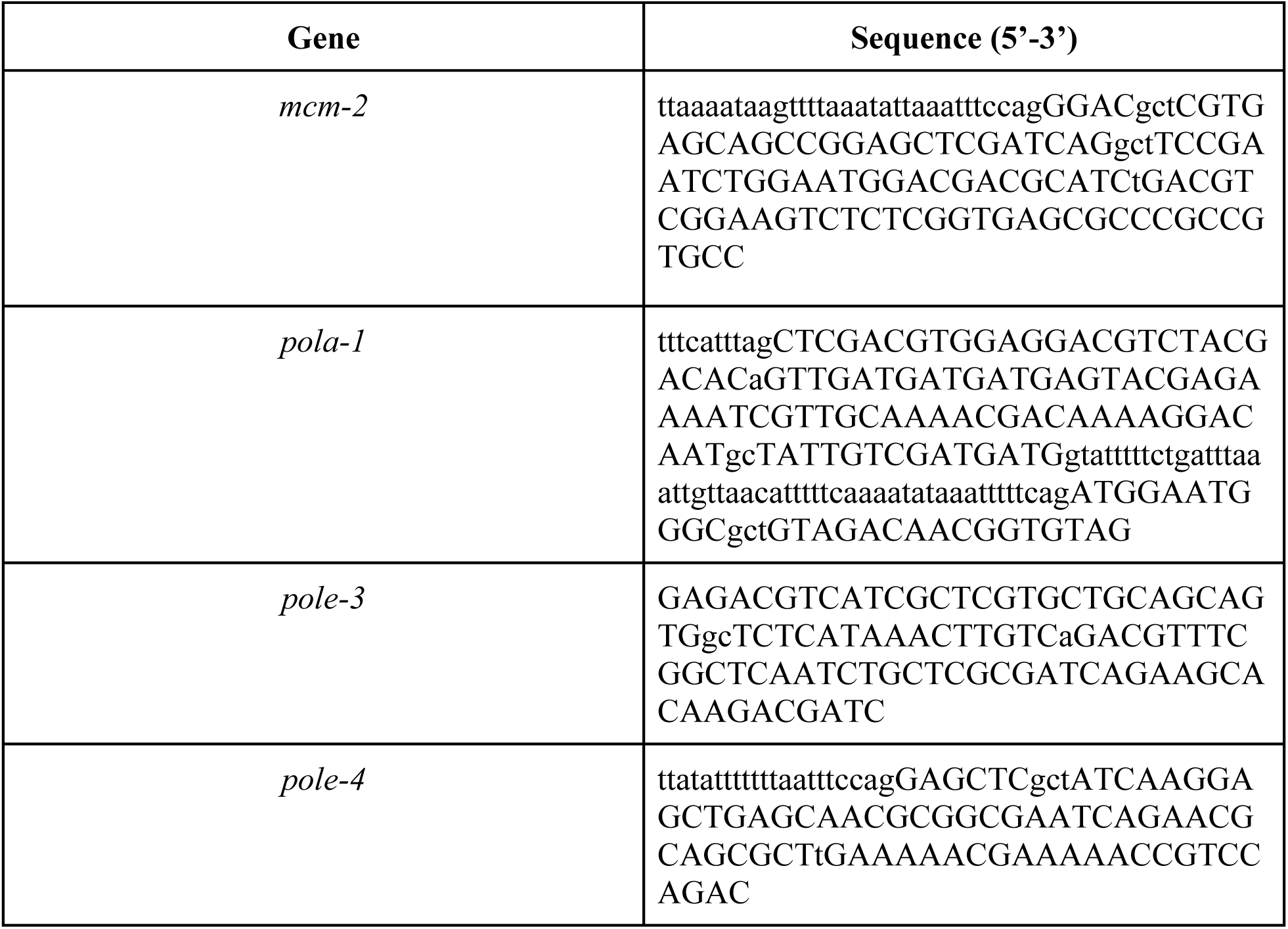
Repair template sequences used in this study.

**Table S7.**
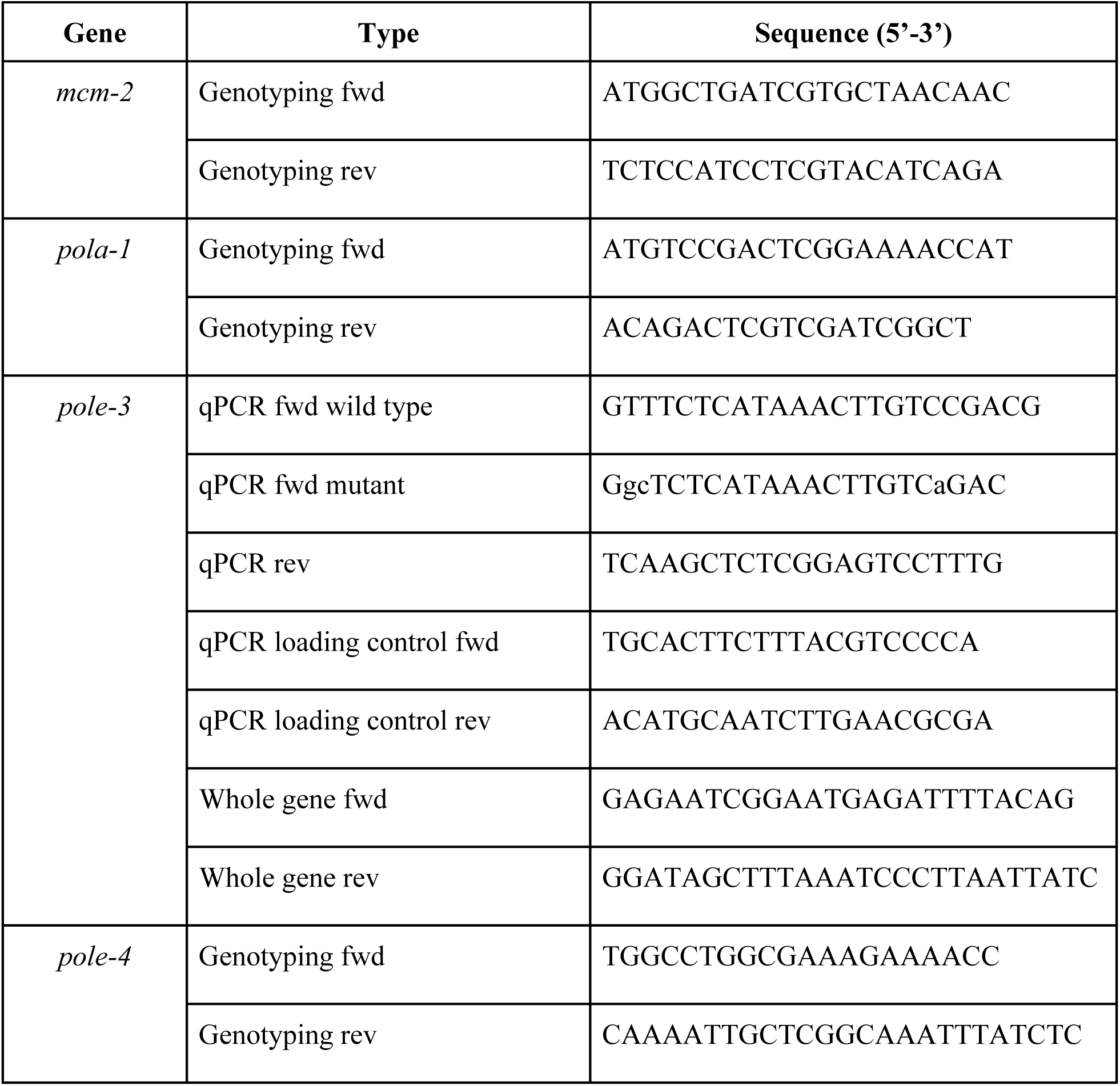
Primer sequences used in this study.

**Table S8.** PCR conditions for genotyping.

| **Gene** | **Number of cycles** | **Annealing temperature (°C)** | **Extension time (s)** |
|---|---|---|---|
| *mcm-2* | 35 | 58 | 30 |
| *pola-1* | 35 | 58 | 40 |
| *pole-4* | 35 | 58 | 45 |
| *pole-3* whole gene | 30 | 55 | 40 |

**Table S9.**
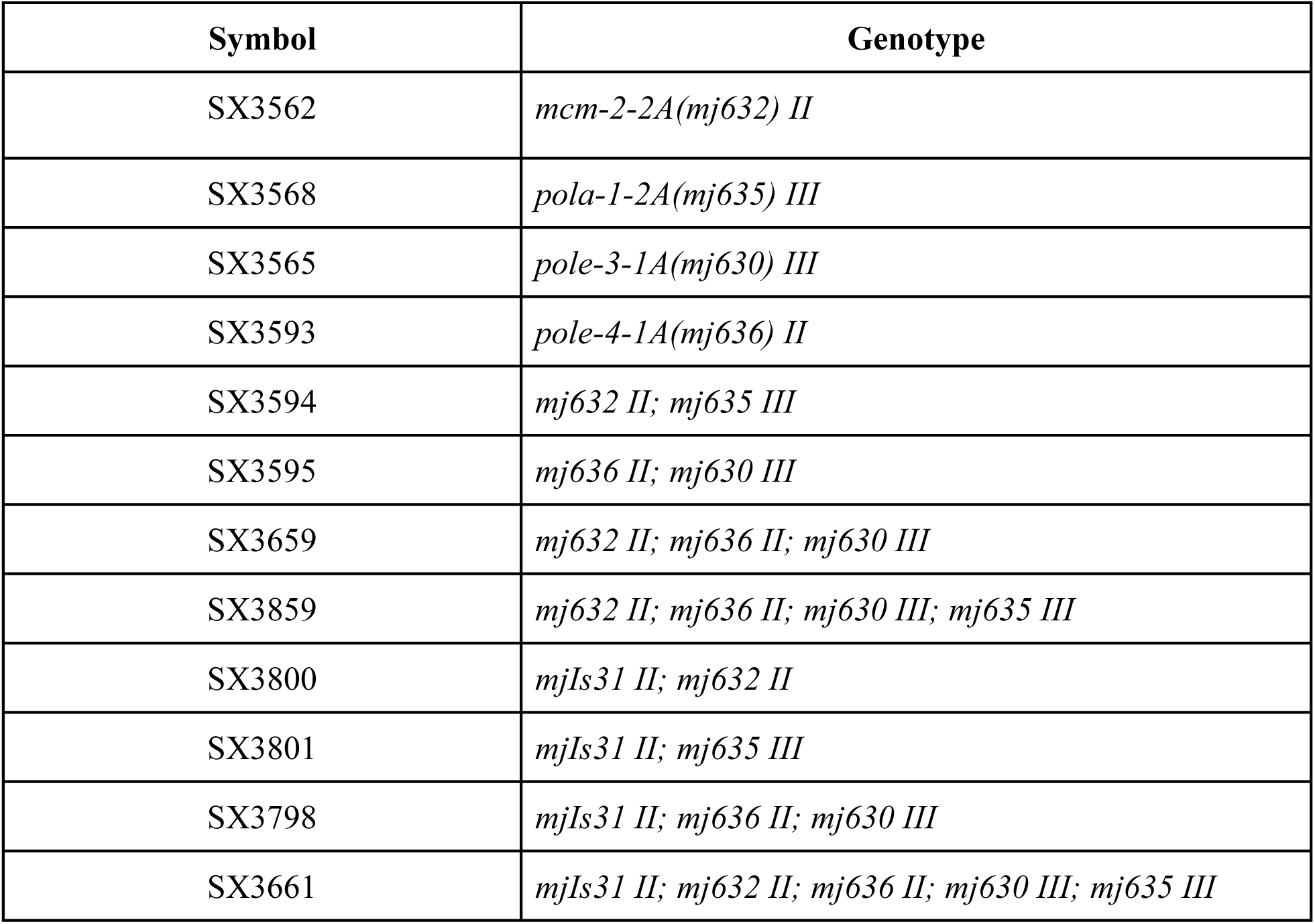
*C. elegans* strains used in this study.

**Table S10.** ChIP antibodies used in this study.

| **Antibody** | **Catalog Number** |
|---|---|
| Anti-Histone H3 | Abcam, ab1791 |
| Anti-Histone H3, trimethyl (Lys9) | Abcam, ab8898 |
| Anti-Histone H3, trimethyl (Lys 27) | Abcam, ab195477 |
| Anti-Histone H3, trimethyl (Lys 4) | Active motif, 39159 |

